# TurboID biotinylates proximal proteins via alternative transamidation reaction

**DOI:** 10.64898/2026.12.18.775143

**Authors:** Maria Cristina Trueba Sanchez, Lucio Spinelli, Kimberley A. E. Meijers, Jaume Luengo Valens, Christopher Árpád Zala, Maarten Altelaar, Zeshi Li, Kelly Stecker

## Abstract

TurboID is a widely used proximity labeling enzyme thought to label nearby proteins through ATP-dependent formation of biotinoyl-5′-AMP and subsequent biotinylation of proximal lysine residues. Here, we uncover a previously unrecognized catalytic activity of TurboID that operates independently of this canonical mechanism. While evaluating modified biotin substrates for alternative peptide enrichment and mass spectrometry workflows, we found that TurboID can utilize substrates lacking the biotin carboxylic acid required for biotinoyl-5′-AMP formation. Instead, our data supports an alternative transamidation-based labeling pathway involving amide bond cleavage and transfer of biotin-derived moieties to proximal proteins. This activity was independently validated using a fluorescent reporter that undergoes signal release upon amide bond processing. Together, these findings reveal unexpected catalytic promiscuity in TurboID, broaden the mechanistic framework of proximity labeling, and provide a foundation for developing new labeling and proteomic detection strategies.

## Introduction

Proximity labeling (PL) has emerged as a powerful approach for interrogating spatial protein organization and protein interaction networks in both *in vitro* and *in vivo* systems. Its versatility has enabled broad applications across diverse biological models, including mammals, plants, and microorganisms [1]. By enabling covalent tagging of proteins within a restricted spatial radius, PL methods can capture transient or weak interactions that are often difficult to preserve using conventional biochemical approaches [2]. Current PL strategies can be broadly classified into enzyme-based and photocatalytic systems. Enzyme-based methods rely on engineered enzymes capable of catalyzing proximity-dependent protein tagging, whereas photocatalytic approaches use light-induced activation of reactive chemical species to label neighboring proteins [3–5].

Enzyme-based PL systems can be further divided according to their labeling mechanism [6]. Some methods depend on direct enzyme-mediated catalysis and do not rely on diffusible intermediates [7–9], while others generate a reactive intermediate that diffuses away from the catalytic enzyme before reacting with proximal proteins [10, 11]. Among the latter, biotin ligase-based systems derived from the bacterial enzyme BirA represent one of the most widely used PL platforms [12]. In particular, TurboID, an engineered promiscuous biotin ligase, has become one of the most broadly adopted PL technologies due to its rapid labeling kinetics and robust activity in living systems [10, 13]. TurboID-mediated labeling is currently understood to require ATP-dependent activation of biotin through formation of the reactive intermediate biotinyl-5′-AMP, which subsequently diffuses from the enzyme active site and covalently modifies proximal proteins. Within this canonical model, the carboxyl group of biotin is considered essential, as it is required for formation of the biotinyl-5′-AMP intermediate [13].

Despite the widespread adoption of TurboID and related PL technologies, current workflows remain limited by constraints in experimental design, their strong dependence on streptavidin-based enrichment, and variability in reproducibility [14]. Especially, the requirement for biotin-based enrichment represents a major limitation for these approaches, as streptavidin pulldown workflows often suffer from non-specific binding of endogenous non-biotinylated proteins. This can generate substantial background signal, particularly in systems where the extent of biotinylation is low relative to the total protein input, complicating data interpretation [15]. Furthermore, conventional enrichment strategies do not allow selective elution of labeled peptides from streptavidin resin and do not generate a readily detectable mass spectrometry signature on modified peptides, thereby preventing direct identification of labeling events [16].

To address these limitations, alternative biotin substrates compatible with TurboID-mediated labeling have been developed to expand the chemical flexibility of proximity labeling while preserving enrichment efficiency. For instance, Li and co-workers introduced a thiol-cleavable biotin analogue (SS-biotin) for use with TurboID [17]. In this design, a disulfide linker is incorporated in the substrate to enable cleavage under reducing conditions. This strategy allows selective release of labeled peptides from streptavidin resin and introduces a defined chemical scar that can be detected by mass spectrometry, enabling direct readout of labeling events. However, despite these advantages, such approaches have not yet seen broad adoption, in part due to limited reproducibility and challenges in extending the method across different cellular compartments.

The design of alternative biotin substrates for TurboID proximity labeling requires careful consideration of the structural features that govern biotin ligase activity [12, 13]. Biotin ligase-mediated proximity labeling is generally understood to depend on two key elements within the substrate: (i) the bicyclic thiolane-ureido moiety required for recognition and binding within the catalytic pocket, and (ii) the biotin carboxyl group required for ATP-dependent formation of biotinyl-5′-AMP. Consequently, chemical modification of biotin for PL applications has been largely constrained by the need to preserve both functionalities.

Motivated by the potential of alternative biotin substrates to overcome current limitations in TurboID-based proximity labeling, we systematically explored a panel of biotin derivatives with varying structural modifications. Unexpectedly, these studies revealed that TurboID can catalyze a previously unrecognized transamidation reaction that is mechanistically distinct from its canonical biotin ligase activity. Specifically, we found that TurboID can cleave internal amide bonds within biotin-derived substrates and transfer the resulting biotin moiety to proximal proteins through a mechanism that does not require the biotin carboxyl group and is therefore independent of the established biotinoyl-5′-AMP labeling pathway. This alternative reactivity provides an explanation for the poor reproducibility observed with SS-biotin and related substrates. Overall, our findings challenge current assumptions regarding the structural requirements for TurboID substrates, reveal an unexpected catalytic promiscuity within TurboID, and suggest that the mechanistic basis of ligase-mediated proximity labeling is substantially broader than currently appreciated.

## Results

### SS-biotin enables TurboID labeling but does not yield detectable MS signatures

Thiol-cleavable biotin strategies previously developed for TurboID labeling offer an attractive solution to obtain direct MS evidence for proximity-mediated labeling events [17]. SS-biotin preserves the structural features required for ligase-mediated activation while introducing a reducible linker intended to facilitate peptide release following streptavidin enrichment. We therefore evaluated whether the disulfide-containing substrate SS-biotin could support extracellular TurboID labeling while enabling downstream mass spectrometric detection of labeled peptides **(Fig. 1A)**.

**Figure 1.**
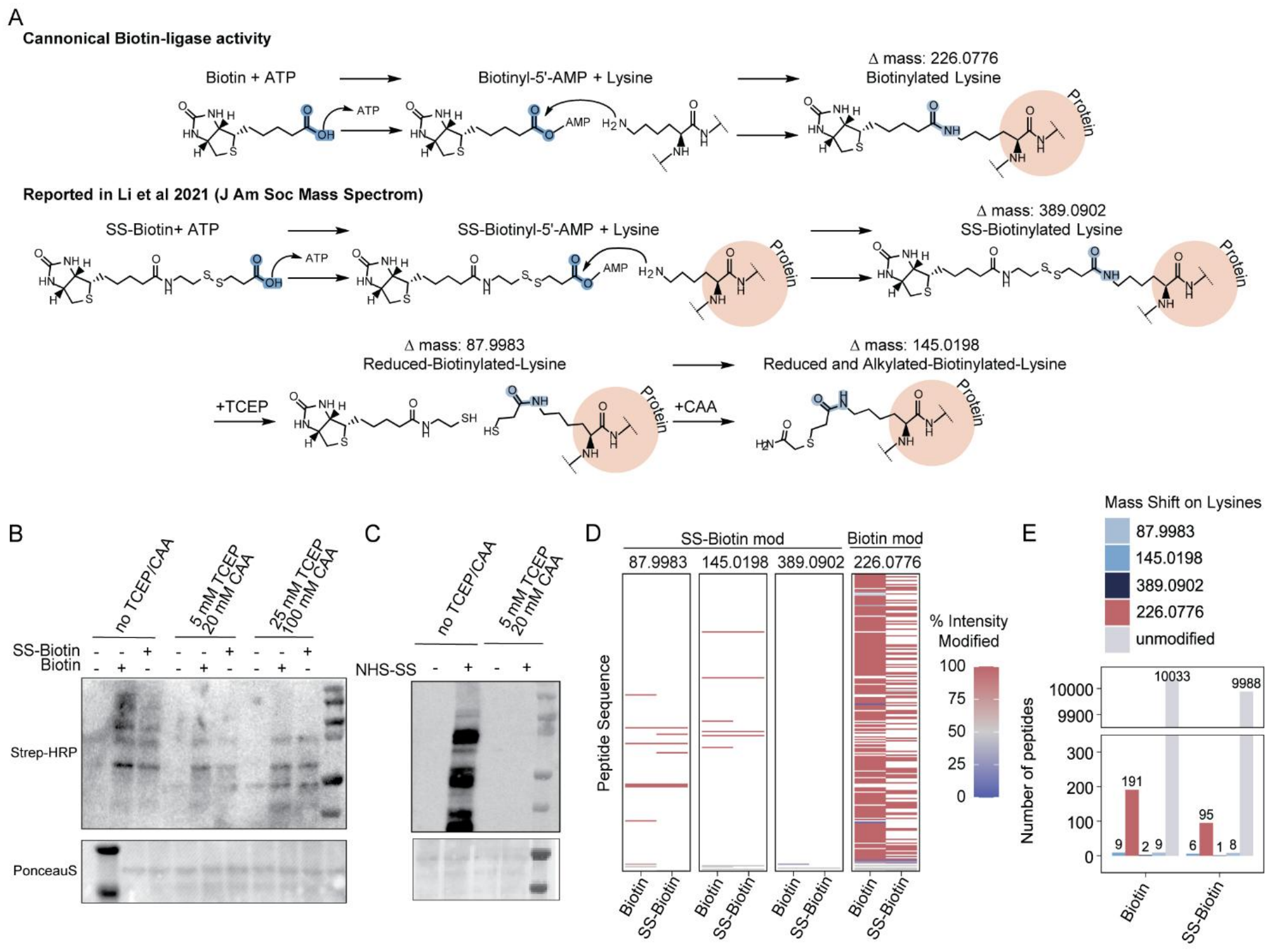
TurboID-mediated SS-biotin labeling is not completely reversed by reduction. **A)** Schematic of the established biotin ligase reaction mechanism involving formation of the reactive biotinyl-5′-AMP intermediate (top). Proposed reaction mechanisms of TurboID in the presence of the SS-biotin derivative. Incorporation of SS-biotin into lysine residues results in a mass shift of 389.0902 Da, while reduction and alkylation yield mass shifts of 87.9983 Da and 145.0198 Da, respectively (bottom). **B)** Streptavidin-HRP detection of biotinylated proteins in whole-cell lysates subjected to different reduction conditions from extracellular TurboID-expressing cells incubated with 100 µM biotin or SS-biotin for 3h at 37°C (top). Ponceau staining showing equal protein loading (bottom).**C)** Positive control for reductive cleavage of SS-biotin using NHS-SS-labeled E. coli lysate under reducing and non-reducing conditions. **D)** Mass spectrometry-detected peptides containing different lysine modifications in cytosolic TurboID-expressing cells incubated overnight at 37°C with 100 µM biotin or SS-biotin. Colors indicate the percentage of total peptide intensity assigned to each lysine modification state. **E)** Number of peptides identified in each sample and their corresponding lysine modifications. Corresponding Streptavidin-HRP blot for D-E panels shown in Fig.S1C.

Extracellular TurboID labeling was performed in cells cultured in biotin-free medium in the presence or absence of 100 µM biotin or SS-biotin. Protein lysates were first analyzed by streptavidin-HRP staining to determine whether SS-biotin supports TurboID-mediated labeling and to compare its efficiency to biotin controls. In parallel, we assessed whether reducing conditions were sufficient to cleave the disulfide linker and release labeled proteins from streptavidin beads. Streptavidin blotting revealed that SS-biotin supports detectable TurboID-mediated protein labeling. However, no appreciable decrease in streptavidin signal was observed following treatment with increasing concentrations of reducing and alkylating agents **(Fig. 1B)**. Similar results were obtained in cytosolic TurboID experiments, including under saturating DTT/IAA or TCEP/CAA conditions **(Fig. S1B,D)**. This data indicated that biotinylated proteins could not be released through disulfide cleavage, despite using SS-biotin substrates.

To exclude the possibility that the lack of elution resulted from insufficient reduction chemistry, chemically labeled *E. coli* lysates generated using NHS-SS-biotin were processed using the same workflow. In this control setting, efficient disulfide bond cleavage and release from streptavidin beads were readily observed **(Fig. 1C)**, confirming that the applied conditions were sufficient to disrupt SS linkages under these experimental conditions. Together, these findings suggest that although TurboID can utilize SS-biotin, the labeled proteins cannot be efficiently cleaved through the introduced disulfide linker.

Despite poor reduction driven peptide release, we next turned to mass spectrometry to directly assess whether SS-biotin-derived modifications could be detected on TurboID-labeled proteins. To maximize labeling and peptide elution from streptavidin beads, cytosolic TurboID reactions were performed overnight in the presence or absence of 100 µM biotin or SS-biotin. Labeling efficiency was confirmed by western blotting prior to enrichment **(Fig. S1C)**. Following streptavidin capture, SS-containing peptides were eluted using 100 mM Tris, 10 mM TCEP, 40 mM CAA, and 1% SDC. To evaluate residual material remaining after elution, bead-bound proteins were additionally subjected to on-bead digestion. Attempts to directly analyze the eluted peptide fractions yielded LC-MS chromatograms largely devoid of peptide signal and were therefore excluded from subsequent comparative analysis.

Mass spectrometric analysis of the bead-bound fractions did not identify peptides carrying the expected SS-biotin-derived modifications or intact SS-biotin adducts, as could be expected if the reduction elution was insufficient. Instead, the predominant modification detected corresponded to canonical lysine biotinylation (+226.0776 Da), which was observed at lower abundance in SS-biotin-treated samples compared to biotin controls **(Fig. 1D).** In total, 191 peptides carrying this modification were identified in biotin-treated samples, compared with 95 peptides in SS-biotin-treated samples. In contrast, putative SS-biotin-derived cleavage products were detected only at low frequency and showed no enrichment in SS-biotin-treated conditions. Specifically, 9 and 6 peptides carrying the reduced and alkylated SS-biotin (+145.0198 Da) modification were identified in biotin- and SS-biotin-treated samples, respectively, while 9 and 8 peptides carrying the reduced SS-biotin (+87.9983 Da) modification were detected across the same conditions **(Fig. 1E)**. Together, these data indicate that although TurboID can utilize SS-biotin for protein labeling, there is no evidence for efficient incorporation or preservation of the disulfide-containing functional group within proximity-labeled proteins under these experimental conditions.

In light of these observations, we reanalyzed publicly available raw mass spectrometry datasets from previous studies reporting SS-biotin-based TurboID labeling [17]. Consistent with our experimental findings, this reanalysis identified only a limited number of peptides carrying the reported SS-derived mass shifts, and these were detected at comparable levels in both TurboID and wild-type (WT) control samples **(Fig. S1E–F)**. While differences in database search strategies, scoring thresholds, and post-processing workflows may contribute to variability in peptide and post-translational modification identification, the available datasets did not provide evidence supporting enrichment of SS-biotin-specific modifications.

### Functionalized biotin derivatives reveal unexpected substrate flexibility of TurboID

Despite the inability to robustly detect SS-biotin-derived peptide signatures following TurboID labeling, the observed tolerance of TurboID toward modified biotin substrates prompted us to explore alternative substrate designs for proximity labeling **(Fig.2)**. To this end, we synthesized a series of branched biotin derivatives that retained the two structural features required for TurboID activity: the enzyme recognition motif and the carboxyl group. These compounds, termed “Boc-Branched (BB-) biotin derivatives; BB1, BB2, and BB3, varied in branch position and spacer length between the recognition motif and carboxyl group. We reasoned that, if efficiently utilized by TurboID, these substrates could transfer a functionalized biotin analogue onto proximal proteins, introducing a customizable chemical handle for downstream processing. Such an approach would expand the utility of proximity labeling beyond conventional biotin enrichment, enabling applications such as selective peptide release, alternative enrichment workflows, and orthogonal chemical manipulations. As proof of concept, two derivatives were further modified with phosphonate groups to generate Phosphonate-Branched (PB) biotin (PB1 and PB2), which were designed to allow phospho-enrichment of labeled peptides after TurboID labeling **(Fig. 2A)**.

**Figure 2.**
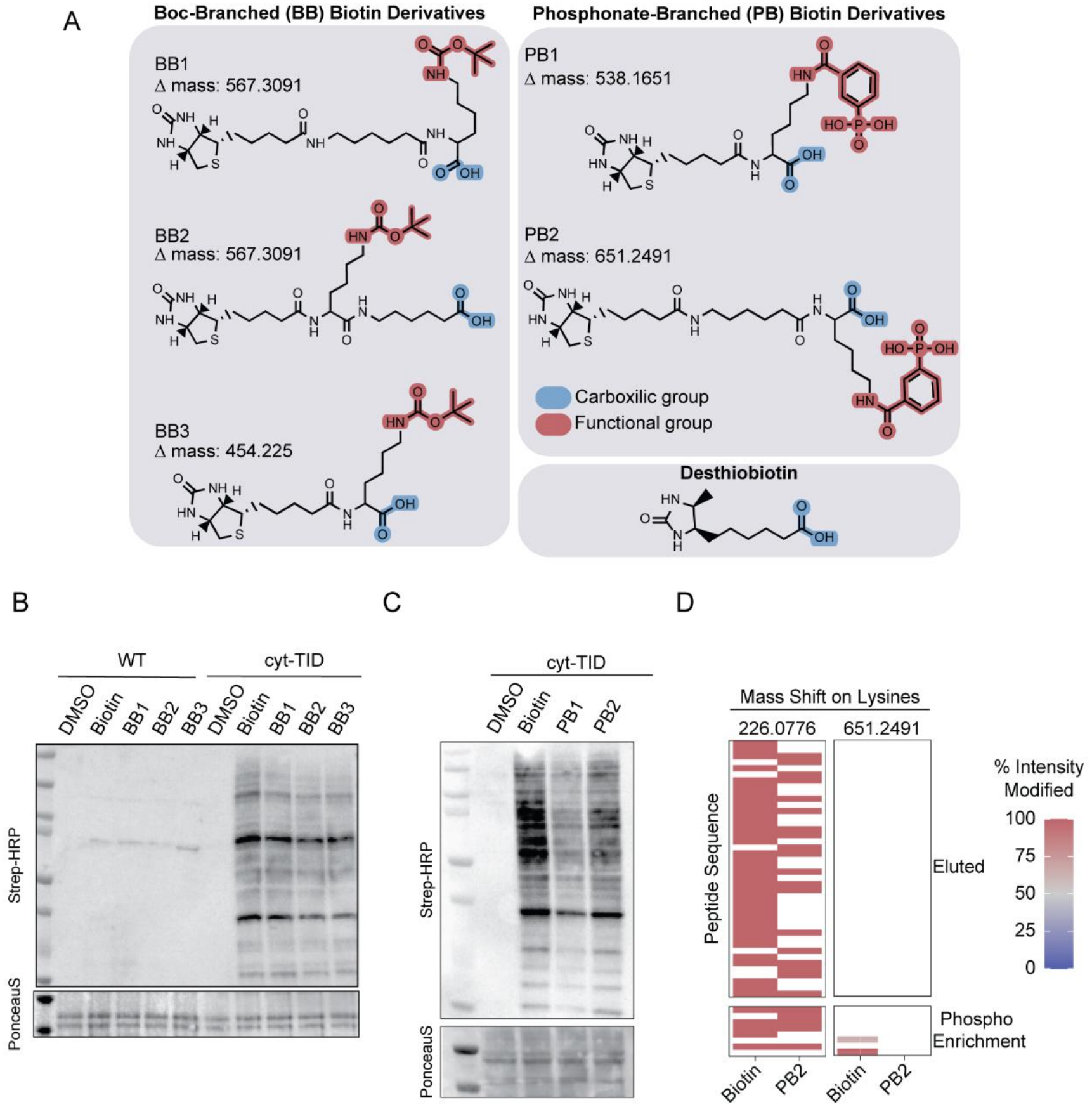
TurboID utilizes distinct biotin derivatives for proximity labeling. **A)** Biotin derivatives used for TurboID-mediated proximity labeling and their expected mass shift on lysines. Boc-Biotin derivatives (BB1, BB2, BB3) contain a tert-butoxy carbamate-containing linker branching out in between the thiolane/ureido portion and the terminal carboxylate (left). PB-biotin derivatives contain a phosphonate handle commonly used for affinity purification (right, top). Desthiobiotin structure shown for comparison (right, bottom). **B-C)** Streptavidin-HRP detection of biotinylated proteins in whole-cell lysates from WT cells or cells expressing cytosolic TurboID (cyt-TID) after incubation with 100 µM of different biotin derivatives for 1 hour at 37°C (top). Ponceau staining indicates equal protein loading (bottom). **D)** Mass spectrometry-detected peptides containing lysine modifications in cytosolic TurboID-expressing cells treated with biotin or PB2-biotin derivative. Colors indicate the proportion of total peptide intensity assigned to each lysine modification state. To ensure detection of the modifications, peptides were either enriched via streptavidin pulldown and then eluted by biotin-displacement (top panel) or lysates were subjected to phospho-enrichment (bottom panel).

Streptavidin-HRP analysis demonstrated that TurboID efficiently utilized all tested biotin branched derivatives for protein labeling, as evidenced by clear biotinylation signals detected by western blotting **(Fig. 2B–C)**. In contrast, desthiobiotin was not compatible with TurboID-mediated labeling, consistent with the requirement for the canonical biotin recognition motif to initiate catalysis **(Fig. S2A).** Overall, the different biotin derivatives generated labeling patterns broadly comparable to those obtained with biotin, with only modest differences in labeling efficiency observed between substrates.

To elucidate the exact modifications introduced by TurboID when using these alternative substrates, labeled lysates were next analyzed by mass spectrometry. Cytosolic TurboID-expressing cells were incubated with 100 µM biotin or PB2-biotin for 1 h at 37 °C. In contrast to previous experiments, on-bead digestion was avoided, as this approach may be suboptimal for recovering lysine-modified peptides. Instead, biotinylated proteins were enriched using streptavidin beads and eluted by biotin competition prior to in-solution digestion. Although this approach resulted in lower overall peptide recovery, it was designed to maximize the detection of biotin-modified peptides. In parallel, the same samples were digested in solution without prior enrichment, and the resulting peptides were subjected to phospho-enrichment to selectively isolate peptides modified with the phosphonate-functionalized biotin derivatives. **(Fig. 2D)**. Despite these complementary enrichment strategies, no peptides carrying the expected PB2-derived modification (+651.2491 Da) were detected in the PB2-biotin sample. Instead, mass spectrometric analysis identified only canonical lysine biotinylation (+226.0776 Da), with overall identification rates comparable to biotin-treated controls **(Fig. S2C)**. Specifically, 36 biotinylated peptides were identified in the biotin control (∼2% of total peptides), compared to 19 peptides in the PB2-biotin condition (∼3% of total peptides). Only two peptides carrying the expected PB2-derived adduct were identified, both in the biotin control sample and thus likely false positives, whereas no peptides bearing this modification were detected in the PB2-treated samples using either enrichment workflow **(Fig. S2D–E)**. Together, these results further support the observation that although TurboID readily accepts structurally modified biotin derivatives as substrates, the expected derivative-specific modifications are not preserved or detectable at the peptide level under the tested experimental conditions.

### Direct MS mapping of TurboID-mediated modifications supports a transamidation-like reaction mechanism

Multiple attempts to incorporate functionalized biotin derivatives into TurboID-mediated protein labeling revealed a consistent discrepancy: while streptavidin-HRP detection indicated robust protein labeling in the presence of these substrates, MS-based peptide analysis identified only the canonical biotinylation mass shift (+226.0776 Da), with no evidence of derivative-specific modifications. These observations suggest that TurboID may utilize the tested biotin derivatives in a manner that results in incorporation of the biotin thiolane/ureido recognition motif into proximal proteins, while the remaining structural features of the substrates are not retained in the final labeling product. Such behavior is difficult to reconcile with the canonical TurboID reaction mechanism, which relies on ATP-dependent formation of biotinyl-5′-AMP through activation of the biotin carboxyl group. We therefore considered alternative reaction pathways that could account for the observed labeling patterns. Based on the shared structural characteristics of the tested derivatives, we hypothesized that TurboID may engage amide-containing linkages within these substrates, leading to a transamidation-like labeling mechanism rather than canonical carboxyl-activated biotinylation **(Fig. 3A)**.

**Figure 3.**
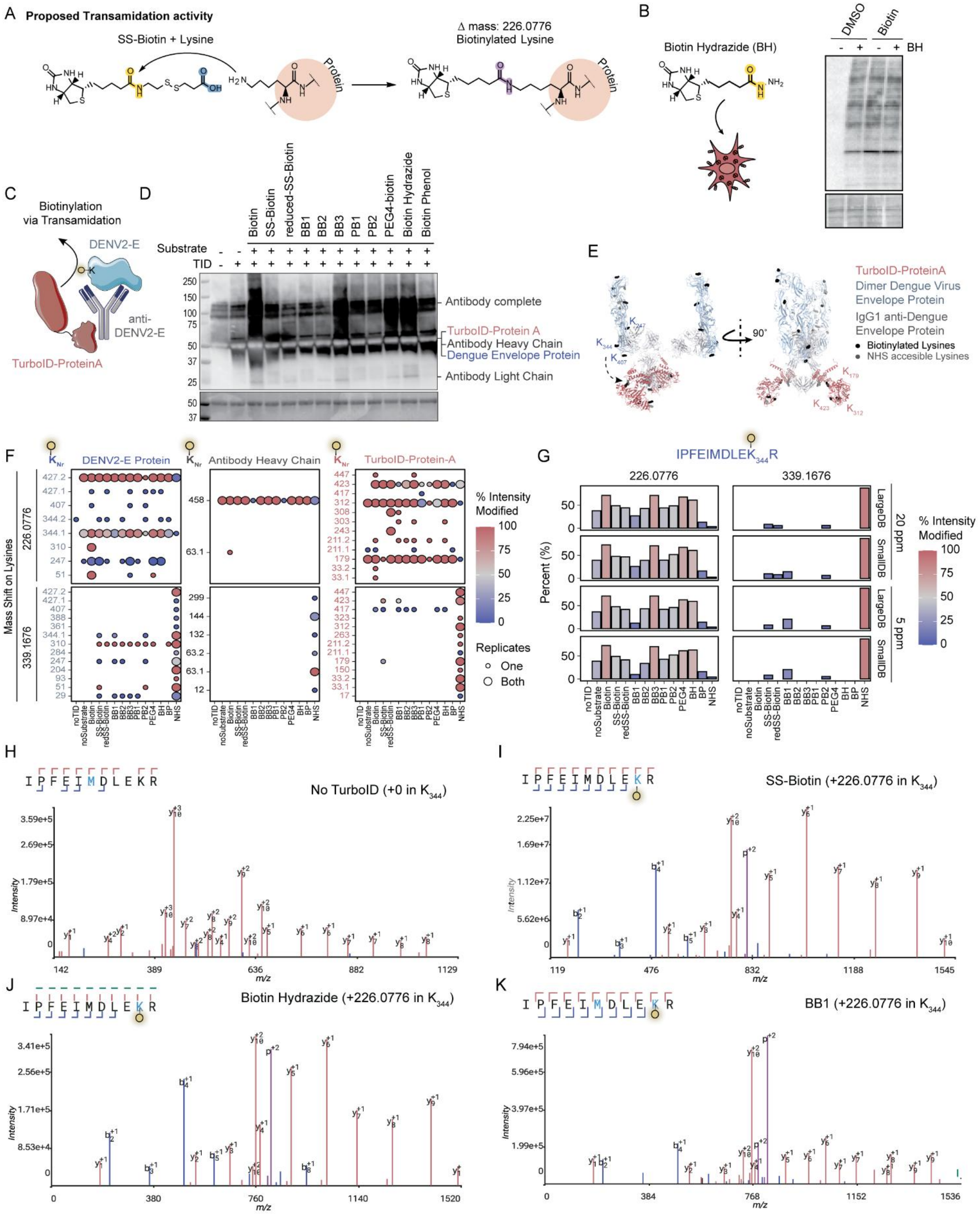
TurboID biotinylates proteins via an alternative chemical reaction involving transamidation. **A)** Proposed chemical mechanism by which TurboID utilizes the amide bond in biotin derivatives to derivatize proximal proteins, resulting in a mass shift of 226.0776 Da on lysine residues. **B)** Streptavidin-HRP detection of biotinylated proteins in whole-cell lysates from cells expressing cytosolic TurboID (cyt-TID) after 1h of incubation in the presence or absence of 100 µM biotin and/or 50 µM biotin-hydrazine (BH) (top). Ponceau staining indicates equal protein loading (bottom). **C)** Schematic representation of in vitro experimental setup to investigate modified peptides without enrichment steps. Purified Ebola virus envelope protein (DENV2-E) was assembled in complex with anti-DENV2-E antibody (anti-DENV2-E) and Protein A-TurboID. **D)** Streptavidin-HRP detection of biotinylated proteins after ProtA-TurboID mediated biotinylation with 50 µM of the indicated substrate for 18h at 37°C. Ponceau staining indicates equal protein loading. **E)** 3D molecular model generated in ChimeraX (Protein A–TurboID in red; anti-DENV2-E antibody in grey; DENV2-E in blue) showing MS-detected TurboID biotinylated lysine residues in black and NHS-LC-biotin accessible lysines in grey. **F)** Global mass spectrometry analysis of in vitro biotinylation reactions. Each bubble represents a detected modified peptide sequence, and the number represents the lysine position in the peptide sequence (subindexes identify different peptides containing same lysine number); bubble size reflects the number of replicates in which the peptide was identified as modified (either with 226.0776 or 339.1617 Da). Colors indicate the percentage of total peptide intensity assigned to each lysine modification state. The same sample was chemically biotinylated with NHS-LC-Biotin for positive control of accessible lysines. **G)** Percentage of modification of DENV2-E peptide IPFEIMDLEK_344_R with biotin (226.0776 Da) or LC-biotin (339.1617 Da) across all samples using four different PTM search settings (large or small database; 5 or 20 ppm precursor and fragment tolerance). **H-K)** Representative MS spectra showing: **H)** unmodified peptide in absence of TurboID; **I)** IPFEIMDLEKR modified with a 226.0776 Da mass shift after SS-biotin addition; **J)** the same modification after biotin hydrazine treatment; **K)** the same modification after biotin-BB1 treatment.

To test this hypothesis, we first examined whether TurboID activity could be supported by a biotin derivative lacking the canonical carboxyl group, which is considered essential for biotinyl-5′-AMP formation [13]. Cytosolic TurboID-expressing cells were incubated for 1 h at 37 °C in the presence or absence of 100 µM biotin and 50 µM biotin hydrazide. Streptavidin-HRP analysis revealed that biotin hydrazide alone was sufficient to support detectable protein labeling, producing signals comparable to those observed with biotin. Notably, biotin hydrazide-mediated labeling remained largely unchanged in the presence or absence of additional biotin or other biotin derivatives, consistent with both substrates operating within the same enzymatic capacity regime and suggesting a shared rate-limiting step in TurboID-mediated labeling **(Fig. 3B; Fig. S2D–E).**

To further investigate the proposed transamidation mechanism, we established a simplified reconstituted system consisting of a defined protein complex that enabled direct MS analysis of lysine modifications without the need for enrichment. In this system, purified dengue virus envelope protein (DENV2-E) was complexed with its corresponding antibody (anti-DENV2E-C10) and coupled to Protein A-TurboID [18], thereby enabling proximity-driven labeling within a minimal and well-defined environment **(Fig. 3C)**. For each biotin derivative, we calculated the expected peptide mass shifts under two alternative mechanistic scenarios: (i) canonical biotinyl-5′-AMP-dependent labeling through the carboxyl group, and (ii) a putative amide-based transamidation mechanism resulting in incorporation of the biotin recognition motif without retention of the substrate’s additional chemical functionalities. Notably, several derivatives lacking a free carboxyl group, including reduced and alkylated SS-biotin, biotin hydrazide, and biotin phenol, were also included to further assess the capacity of TurboID to utilize non-canonical substrates **(Fig. S3–S4).**

The reconstituted system was incubated overnight at 37 °C in the presence or absence of TurboID and 50 µM of the respective substrates. Streptavidin-HRP analysis revealed increased biotinylation signals in all samples containing TurboID relative to the no-enzyme control, confirming that labeling was enzyme-dependent. Among the tested substrates, BB3-biotin, PEG-4-biotin, and biotin hydrazide (BH) produced labeling intensities most comparable to biotin, whereas the remaining derivatives displayed reduced signal intensity **(Fig. 3D)**. All samples were subsequently processed for mass spectrometric analysis and digested using either trypsin or chymotrypsin. The experiment was performed in biological duplicate and yielded highly consistent results across replicates. Note that due to limited reactive material, the second PB2 replicate could not be performed, precluding reproducibility assessment. Chemically labeled DENV2-E–anti-DENV2-E–ProteinA-TurboID complexes generated using NHS-LC-biotin were included as controls to assess lysine accessibility within the reconstituted system.

Because additional lysine modifications beyond the expected products could not be excluded *a priori*, we initially performed an open modification search restricted to lysine-containing peptides across all samples in both the trypsin- and chymotrypsin-digested datasets **(Fig. S5)**. To ensure robust identification of reproducible mass shifts, open searches were performed with both standard (20 ppm precursor and fragment tolerance) and highly restrictive (5 ppm precursor and fragment tolerance) settings. To prioritize modifications of potential relevance, only mass shifts representing at least 0.5% of peptide-spectrum matches (PSMs) within each sample were considered for downstream analysis. Focusing on the mass range compatible with biotin-derived modifications (+100 to +1000 Da), all detected mass shifts were compared against the expected masses of the tested biotin derivatives and their common secondary modifications (e.g., oxidation). However, none could be unambiguously assigned to any of the designed compounds. Nevertheless, most abundant mass shifts within this range were classified as *possible biotin-derived modifications* and subjected to further analysis. **(Fig. S5A-C)**.

Notably, across all open-search analyses, canonical lysine biotinylation (+226.0776 Da) and NHS-LC-biotin modification (+339.1676 Da) were consistently detected above the sample-specific 1% modified PSM threshold. In contrast, other mass shifts were either not reproducibly observed across conditions or occurred at frequencies close to background levels, precluding confident interpretation.

To determine whether alternative biotin derivatives generate distinct protein adducts, we next performed a targeted database focused on lysine modifications. The search included canonical lysine biotinylation (+226.0776 Da), NHS-LC-biotinylation (+339.1676 Da), all theoretically predicted substrate-derived mass shifts, and several abundant but unassigned modifications identified in the open-search analysis **(Fig. S3–S4, Table 1)**. Across all datasets, only two lysine modifications were consistently detected: +226.0776 Da and +339.1676 Da **(Fig. 3F; Fig. S6-S7)**. Importantly, none of the predicted derivative-specific mass shifts were identified, despite explicit inclusion in the search space.

**Table 1.** Overview of commercially available biotin derivatives tested in this study.

| **Biotin Derivative** | **Purity** | **Provider** | **CAS #** |
|---|---|---|---|
| Biotin | >99% | Merk | 58-85-5 |
| Desthiobiotin | >98% | Merk | 533-48-2 |
| Biotin Hydrazide | >98% | BroadPharm | 66640-86-6 |
| Biotin Phenol | n.a | BroadPharm | 41994-02-9 |
| PEG-4-Biotin | >98% | BroadPharm | 721431-18-1 |
| SS-Biotin | >95% | Merk | 104582-29-8 |
| Biotin-AMC | >98% | Biosynth | 191223-35-5 |
| Biotin-LC-NHS | 97% | BroadPharm | 35013-72-0 |

**Table 2.** Mass shifts in Lysines (K) included in targeted PTM searches across different experiments.

| **Experiment** | **Delta Mass on Lysines (Da)** |
|---|---|
| Cell lysates Biotin and SS-Biotin &<br>Li et al. Reanalysis | 87.9983 |
|  | 145.0198 |
|  | 226.0776 |
|  | 389.0902 |
| Cell lysates Biotin and Biotin-PB2 | 226.0776 |
|  | 651.2491 |
|  | 538.1651 |
| In vitro biotinylation with ProteinA-TurboID<br>And all tested alternative substrates | 226.0776 |
|  | 339.1676 |
|  | 100.0576 |
|  | 567.3076 |
|  | 454.2276 |
|  | 436.2144 |
|  | 473.2276 |
|  | 183.9976 |
|  | 538.1676 |
|  | 651.2476 |
|  | 666.3042 |
|  | 272.1254 |
|  | 372.12782 |
|  | 389.0976 |

The +339.1676 Da modification was readily detected in NHS-LC-biotin positive controls, confirming accurate identification of this adduct and indicating that approximately one-third of lysines within the complex were accessible for modification under the experimental conditions. Although the predominant TurboID-dependent modification was +226.0776 Da, low-frequency +339.1676 Da modifications were also observed on several DENV2-E lysines (K_247_, K_310_, and K_344_) **(Fig. 3F-G; Fig. S6)**. Because all in-house synthesized biotin derivatives contain two amide bonds, cleavage and transfer at either bond during a transamidation-like reaction could theoretically generate lysine adducts corresponding to either +226.0776 Da or +339.1676 Da **(Fig. S8A-C)**. The occasional detection of the +339.1676 Da adduct, observed only for derivatives containing two amide bonds, is therefore consistent with and provides additional support for a TurboID-mediated transamidation-like reaction mechanism.

Across all experiments, the predominant TurboID-dependent modification detected was +226.0776 Da. Trypsin and chymotrypsin datasets consistently identified comparable numbers of +226.0776 Da-modified peptides, all absent from no-TurboID controls **(Fig. S6, S7)**. Within the DENV2-E–anti-DENV2-E–ProteinA-TurboID complex, five modified peptides corresponding to lysines K_247_, K_344_, K_407_, and K_427_ were identified exclusively in TurboID-containing samples. These residues are among the solvent-accessible lysines located closest to the ProteinA-TurboID fusion in the structural model, consistent with proximity-dependent labeling **(Fig. 3E-F)**. Chymotrypsin digestion independently confirmed modification of K_344_, K_407_, and K_427_ **(Fig. S7).**

Closer examination of modification occupancy at the TurboID-proximal lysine K_344_ revealed substantial differences across substrates. **(Fig. 3G, Fig,S9).** Biotin, BB3-Biotin, PEG-4-biotin, and biotin hydrazide produced the highest levels of +226.0776 Da modification, whereas BB1-Biotin and biotin phenol (BP) showed markedly lower occupancy. These trends closely matched streptavidin-HRP labeling intensities **(Fig. 3D),** linking site-specific modification to overall labeling efficiency. The reduced activity of bulkier or aromatic derivatives compared with smaller, more linear substrates suggests that TurboID-mediated transamidation is influenced by substrate architecture, providing further insight into the structural constraints governing this reaction.

Manual inspection of MS/MS spectra further confirmed confident localization of both +226.0776 Da and +339.1676 Da modifications to lysine residues within DENV2-E **(Fig. 3H-K; Fig. S8B-E)**. Collectively, these results demonstrate that alternative biotin derivatives predominantly yield the canonical +226.0776 Da biotinylation product on proximal lysines, while no evidence was obtained for the formation of derivative-specific protein adducts. These findings support a model in which TurboID-mediated labeling proceeds through a transamidation-like mechanism that transfers the biotin recognition motif independently of the substrate’s terminal carboxyl group.

### Biotin-AMC cleavage provides orthogonal validation of TurboID Transamidation

To orthogonally validate our hypothesis, we challenged TurboID with N-d-biotinyl-7-amino-4-methylcoumarin (biotin-AMC), a commercially available substrate commonly used to assess biotinidase activity [19]. We hypothesized that if TurboID can mediate amide bond processing within biotin-derived substrates, it should be capable of utilizing the amide linkage connecting the biotin recognition motif to the fluorescent 4-methylcoumarin group, thereby enabling release of the fluorophore. Liberation of free 4-methylcoumarin (4-MC) would be expected to result in a measurable increase in fluorescence emission at 430 nm **(Fig. 4A).**

**Figure 4.**
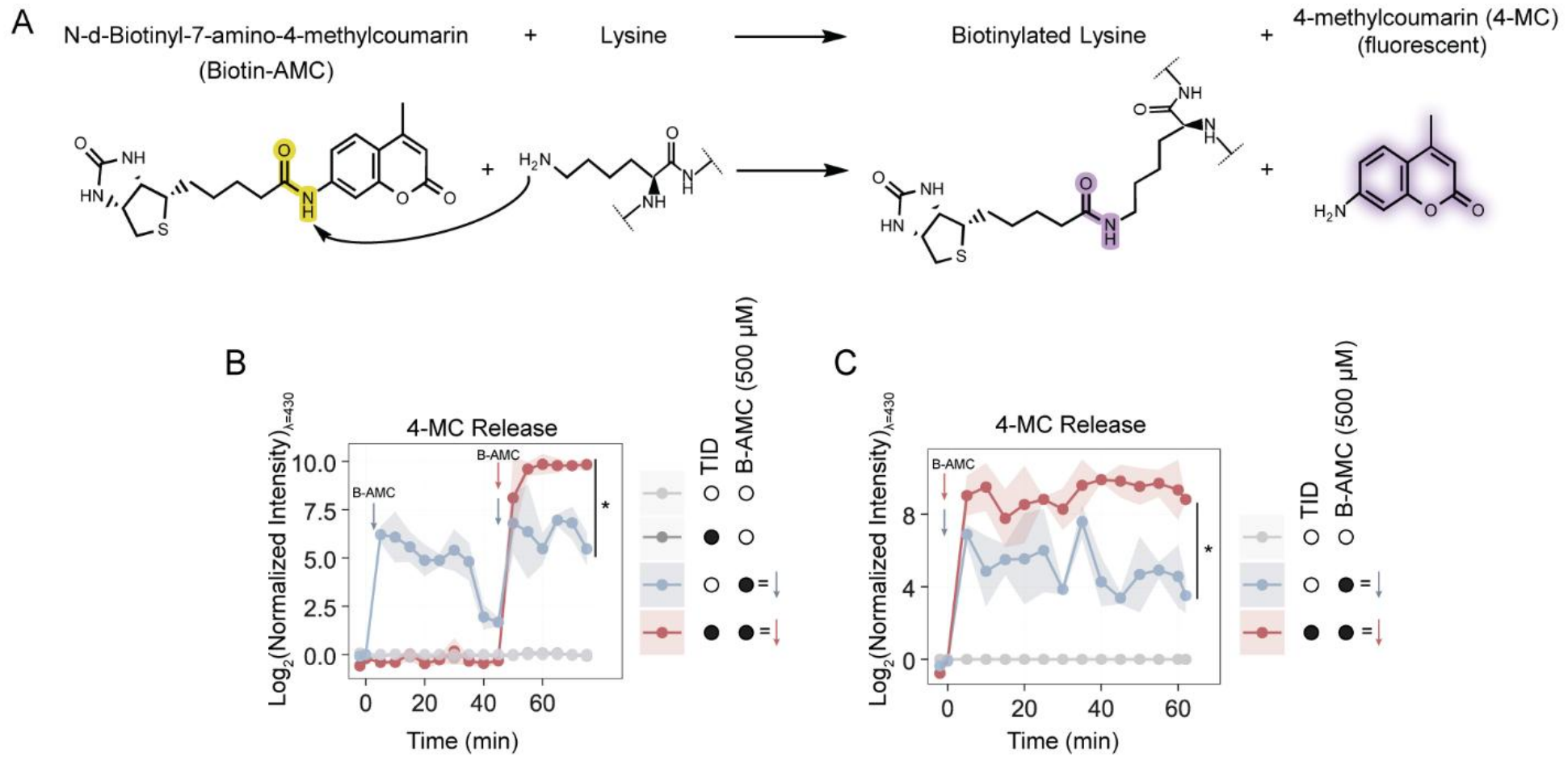
TurboID transamidation activity releases the functional group from biotin derivatives via amide bond modification. **A)** Proposed chemical mechanism in which TurboID utilizes the amide bond of biotin derivatives to label proximal proteins. N-D-biotinyl-7-amino-4-methylcoumarin (AMC) is modified at the amide bond, resulting in release of 4-methylcoumarin (fluorescent compound) into the medium. **B-C)** Log2-normalized fluorescence intensity measured at 430 nm in reactions containing DENV2-E / anti-DENV2-W + ProtA-TID alone (grey), B-AMC alone (blue), or their combination (red). Three independent experiments were performed with similar results. Significance (*) represents a p-value lower than 0.05 calculated with ANOVA statistical test. Arrows represent time of addition of B-AMC, initially in absence of TurboID and eventually in presence and absence of TurboID.

To test this, TurboID-dependent 4-MC release was monitored over time in three independent experiments using the DENV2-E-anti-DENV2E-ProteinA-TurboID complex. Samples were incubated in the presence or absence of biotin-AMC, and fluorescence intensity was recorded every 5 min over more than 1 h period. To establish baseline fluorescence, biotin-AMC (50 µM) was monitored for more than 40 min in a sample lacking TurboID. Biotin-AMC was then increased to a final concentration of up to 500 µM in both the TurboID-containing (red) and no-TurboID (blue) samples, after which fluorescence was monitored in parallel **(Fig. 4B).** In all experiments, AMC-containing reactions exhibited increased fluorescence relative to background and control conditions, consistent with TurboID-dependent release of 4-MC **(Fig. 4B–C; Fig.S11-12)**. These observations support the notion that TurboID can process amide-linked biotin derivatives, resulting in cleavage and release of the downstream chemical moiety.

The same samples were subsequently subjected to mass spectrometric analysis and incorporated into the targeted modification search workflow described above. Although incubation times were shorter than in previous labeling experiments, resulting in reduced overall labeling levels, canonical lysine biotinylation (+226.0776 Da) was still detected on both DENV2-E and anti-DENV2E proteins in the presence of TurboID **(Fig. S10A–B)**. Together, these results further support a model in which TurboID can mediate transamidation-like reactions involving amide-containing biotin derivatives.

## Discussion

TurboID-mediated proximity labeling is a widely used technology for interrogating protein interaction networks and their spatial localization [1, 20, 21]. It is currently understood to require biotin and ATP, leading to formation of the reactive intermediate biotinyl-5’-AMP, which diffuses away from TurboID and drives covalent biotinylation of proximal proteins [13] **(Fig. 1A).** In this study, we demonstrate that TurboID can utilize biotin-derived substrates lacking a free carboxylic acid group to introduce a +226.0776 Da modification on nearby protein lysines **(Fig. 3)**. Our data suggest that labeling in this context involves engagement of internal amide bonds within the substrate, consistent with a transamidation-like reaction between amide-containing biotin derivatives and protein amines **(Fig. 4)**, thereby expanding the substrate scope of TurboID beyond canonical carboxyl-adenylation chemistry.

These findings challenge the canonical model of TurboID activity, which is centered on ATP-dependent activation and formation of the biotinyl-5’-AMP intermediate. Efficient labeling was still observed in the absence of a free substrate carboxylic acid group, indicating that carboxyl-adenylation is not strictly required for TurboID-mediated proximity labeling **(Fig. 3B)**. While we do not exclude that a minor fraction of labeling events may still proceed through canonical activation of biotin or biotin-like moieties (e.g., SS-biotin, as previously reported by Li et al., 2021 [17]), our data strongly support amide bond engagement as the predominant labeling route under the conditions tested, consistent with the lack of reductive peptide release observed in SS-biotinylated TurboID lysates **(Fig. 1B,C).**

Although our data supports a transamidation-like labeling reaction, the underlying chemical mechanism cannot yet be unambiguously resolved. At least two non-mutually exclusive mechanistic scenarios may explain our observations. First, TurboID may directly catalyze a transamidation-like exchange between substrate amide groups and proximal lysine residues. Such a mechanism, analogous to other enzyme-mediated proximity labeling systems including PUP-IT [8], LIPSTIC [22], and FucoID [23], would require not only spatial proximity but also precise positioning of lysine side chains within or near the TurboID catalytic environment. Alternatively, labeling may proceed through formation of a reactive intermediate distinct from biotinyl-5’-AMP but functionally analogous in its reactivity toward nucleophiles. Although generation of biotinyl-5’-AMP in the absence of a free carboxylic acid appears unlikely, the possibility of related activated intermediates cannot currently be excluded. Additionally, the role of ATP in the proposed alternative activity requires further research. In a direct catalytic exchange model, ATP may not participate in intermediate formation but could still contribute indirectly by stabilizing conformational states of TurboID permissive for catalysis.

The proposed mechanism further predicts that substrate identity should primarily influence reaction efficiency and bond accessibility rather than the chemical identity of the final protein modification. Consistent with this, all tested substrates generated the same lysine modification, corresponding to either +226.0776 Da or, in some cases, +339.1676 Da. In contrast, labeling efficiency varied substantially depending on substrate structure **(Fig. 3 D-G)**. Larger derivatives such as BB1 and BB2-biotin exhibited markedly reduced labeling compared to BB3-biotin, whose biotinylation profile closely resembled the canonical biotin control. Similarly, biotin hydrazine (BH) and biotin phenol (BP) displayed substantially different labeling efficiencies despite comparable molecular size. We hypothesize that the aromatic moiety present in BP negatively affects catalytic efficiency through steric constraints within the TurboID active site. More generally, substrate accessibility and amide bond presentation appear to be major determinants of labeling efficiency when alternative substrates are used.

Beyond overall efficiency differences, substrate architecture also appears to influence the positional engagement of reactive amide bonds. BB1 and PB2-biotin showed increased incorporation through the second amide bond compared to BB2-biotin, resulting in the +339.1676 Da modification. This likely reflects differences in branching architecture that alter bond accessibility and reactivity. Importantly, BB3 and PB1-biotin lack a second amide bond and accordingly did not produce the +339.1676 Da modification, providing a negative control that supports assignment of this mass shift to second-amide engagement. Collectively, these observations suggest that TurboID preferentially engages the first accessible amide bond, while secondary amide bonds can also be utilized under favorable structural configurations.

These findings have important implications for the broader field of proximity labeling. In particular, it remains unclear whether the catalytic behavior described here is unique to TurboID or is also present in other engineered BirA variants such as BioID2 [24] or ultraID [25]. Given that TurboID was generated through directed evolution, the activity described here may represent a byproduct of selection for enhanced labeling efficiency [13]. Such activity may also contribute to the high catalytic rates frequently associated with TurboID and often interpreted as elevated background labeling in proximity proteomics experiments. Further work will therefore be required to determine whether this behavior is shared across other biotin-derived proximity labeling systems or is specific to the TurboID scaffold.

An additional implication of this model is that previously modified proteins may themselves become substrates for subsequent labeling events. Within the mechanism proposed here, lysine modification can occur through engagement of amide-containing biotin derivatives, provided that the reactive bond is positioned within an accessible distance from the biotin recognition moiety. Interestingly, biotinylated lysines themselves satisfy these requirements, raising the possibility that previously labeled proteins may participate in additional catalytic cycles. In this scenario, TurboID could promote iterative transfer or reshuffling of biotinylated lysine modifications between nearby proteins. If such reshuffling occurs, it could provide a mechanistic explanation for the elevated background labeling frequently observed in TurboID experiments, a feature less pronounced in other BirA variants and therefore potentially linked to the engineered TurboID scaffold. This interpretation is consistent with the observation that TurboID still induces detectable biotinylation of nearby proteins in the absence of exogenous substrate (e.g., DENV2-E in this study), as demonstrated by comparisons between no-TurboID and no-substrate controls **(Fig. 3)**, despite the apparent absence of available substrate under these conditions.

These considerations raise important questions regarding interpretation of TurboID-based proximity labeling experiments, particularly whether potential biotin exchange or reshuffling events could influence labeling specificity. Nevertheless, if such reactions remain spatially constrained within the immediate vicinity of the enzyme, the resulting labeling patterns may still preserve the local spatial information required for proximity proteomics applications.

Finally, these findings open new opportunities for methodological development. Exploiting alternative substrate chemistries may substantially expand the versatility of proximity labeling approaches. For example, truly membrane-impermeable biotin derivatives could reduce background labeling in surface microdomain mapping applications, similar in concept to LaccID [26] but without requiring modification of the catalytic enzyme. Likewise, caged substrates that expose reactive amide functionality upon photocatalytic activation may improve temporal and spatial control of labeling [27]. More broadly, biotin derivatives designed to exploit transamidation reactivity may enable engineering of cleavable linkages that facilitate peptide elution in affinity enrichment workflows and related proteomic applications [28, 29]. Taken together, these mechanistic and structural insights provide a foundation for rational engineering of substrate chemistry in next-generation proximity labeling systems.

## Conclusion

This study provides evidence that TurboID-mediated proximity labeling can occur through a previously uncharacterized mechanism involving engagement of internal amide bonds within biotin-derived substrates, independently of canonical carboxyl-adenylation chemistry. Through systematic characterization of alternative biotin derivatives and mass spectrometry-based identification of modified peptides, we demonstrate that TurboID is capable of introducing consistent lysine modifications even in the absence of a free carboxylic acid group. These findings expand the current understanding of TurboID catalytic activity, reveal previously unappreciated structural determinants governing substrate utilization, and suggest that engineered biotin ligases may possess broader chemical reactivity than originally anticipated. Beyond their mechanistic implications, our results raise important considerations regarding interpretation of TurboID-based proximity labeling experiments and provide a conceptual framework for the development of next-generation proximity labeling strategies with improved spatial control, reduced background labeling, and enhanced compatibility with downstream proteomic workflows.

## Materials & methods

### Cells and Cultures

The human chronic myelogenous leukemia cell line K562 was obtained from American Type Culture Collection (ATCC). K562 cells were cultured in RPMI 1640 medium containing stable L-glutamine (Capricorn) supplemented with 5% biotin-depleted fetal bovine serum (FBS; Thermo Fisher Scientific, Cat# A5256701, Lot# 2503996), 1% penicillin/streptomycin (Thermo Fisher Scientific), 1% MEM non-essential amino acids (Capricorn), and 1 mM sodium pyruvate (Capricorn). HEK293T cells (ATCC) were cultured in DMEM High Glucose (4.5 g/L), with Stable Glutamine, with Sodium Pyruvate (Capricorn) supplemented with 5% FBS (Thermo Fisher Scientific, Cat# A5256701, Lot# 2503996) and 1% penicillin/streptomycin. All cells were maintained at 37°C in a humidified incubator with 5% CO₂.

### Lentivirus Production and Stable Cell Line Generation

Lentiviral particles were produced as previously described [30]. In brief, Poly-L-lysine–coated 10-cm dishes (Thermo Fisher Scientific) were seeded with 2 × 10⁶ HEK293T cells in Opti-MEM medium supplemented with 5% FBS, 1% L-glutamine and 10 mM sodium pyruvate. After 24 h, cells were transfected with 3 µg lentiviral plasmid containing the protein of interest (GPI-TurboID or Cytosolic-TurboID), 0.75 µg pMD2.G and 2.25 µg psPAX2 (both from Addgene). DNA was mixed at a 1:2 ratio with jetPRIME DNA and siRNA transfection reagent (Westburg Life Sciences) according to the manufacturer’s instructions and added dropwise to the cells. Cell culture supernatant containing GPI-TurboID lentiviral particles was collected 48 h and 72 h post-transfection, filtered through a 0.45 µm filter (Merck), and concentrated using Amicon Ultra-15 centrifugal filter units (Merck). Concentrated viral particles were aliquoted and stored at −80 °C until further use.

Lentiviral titer was determined by transducing 50,000 K562 cells with serial dilutions of concentrated viral particles (1:10, 1:100, 1:1,000 and 1:10,000). Polybrene (Polybrene, Merck) was added at a final concentration of 8 µg/mL to enhance viral particle attachment to the cells. Cells were subjected to spinoculation for 45 min at 1000 x g and 33 °C and subsequently incubated at 37 °C in a 5% CO₂ incubator. Transduction efficiency was determined 4 days post-infection by flow cytometry through detection of HA-tag (APC andti-HA.11 Epitope Tag antibody, BioLegend) using a BD FACSSymphony A1 Flow cytometer. The experimentally calculated viral titer was 7.825 × 10^9^ IU/mL, calculated as:

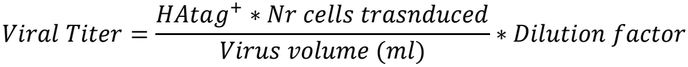

Finally, K562 cells were infected with 30 µL of concentrated viral particles, corresponding to a multiplicity of infection (MOI) of 4.6. Polybrene was added at a final concentration of 8 µg/mL to enhance viral particle attachment to the cells, and spinoculation was performed as previously described. Cells were incubated for 4 days and subsequently selected with 5–10 µg/mL Blasticidin S (Gibco™ Blasticidin S HCl) for two weeks.

### Biotin derivatives: Commercial sources and synthesis

#### Synthesis of Boc-Branched Biotin derivatives

**BB3: N-(Biotinyl)-L-Lysine(Boc).**

Biotin-NHS (BroadPharm, BP-22106) (200 mg, 0.586 mmol) was dissolved in 4.3 mL DMF in a 50 mL round-bottom flask with triethylamine (TEA) (81.0 μL, 0.580 mmol). H-Lys(Boc)-OH (72.2 mg, 0.294 mmol) was added. The mixture was cloudy and was stirred at 50 °C for 3h. The reaction was monitored by TLC (EtOAc:MeOH:H2O 5:2.5:0.5) and ESI-MS. The crude was azeotropically dried with toluene under reduced pressure. This was purified through silica column chromatography (EtOAc:MeOH 10:2.5 to EtOAc:MeOH:H2O 10:2.5:0.5, with 0.1% TEA) to obtain purified 3 with a yield of 68%. The product was obtained as a white powder.

### BB2: N-(Biotinyl)-L-Lysine(Boc)-6-aminohexanamide

BB3 (100 mg, 0.212 mmol) was dissolved in 4.2 mL DMF in a 50 mL round-bottom flask. NHS (29.2 mg, 0.254 mmol) and EDC·HCl (61.7 mg, 0.131 mmol) were added, and the mixture was stirred at room temperature for 20h. The reaction was monitored by TLC (EtOAc:MeOH:H2O 10:2.5:0.25) and ESI-MS. The crude was washed with EtOAc and brine (saturated sodium chloride solution), the organic layer was collected and dried over Na2SO4. After filtration, the crude was azeotropically dried with toluene under reduced pressure to afford the N-(Biotinyl)-L-Lysine(Boc)-NHS, which was used without further purification. The impure NHS ester above (approx. 0.212 mmol) was dissolved in 4.2 mL in a 50 mL round-bottom flask. TEA (44 μL, 0.317 mmol) and 6-aminohexanoic acid (41.6 mg, 0.317 mmol) were added, but did not fully dissolve. This was stirred at room temperature for 1h and consequently at 50 °C for 1.5h. The reaction was monitored by TLC (EtOAc:MeOH:H2O 10:2.5:0.25). The crude was azeotropically dried with toluene under reduced pressure. This was purified through silica column chromatography (EtOAc:MeOH 4:1 to EtOAc:MeOH:H2O 50:12.5:0.5) to obtain purified BB2 with a yield of 38% (over 2 steps). The product was obtained as a white powder.

### BB1: N-(Biotinyl)-6-aminohexanoyl-L-Lysine(Boc)

Biotin-Lc-NHS (BroadPharm, BP-22108) (101 mg, 0.222 mmol) was dissolved in 4.3 mL DMF in a 50 mL round-bottom flask. TEA (61 μL, 0.440 mmol) and H-Lys(Boc)-OH (82.3 mg, 0.334 mmol) were added, but did not fully dissolve. This was stirred at room temperature for 4h until Biotin-Lc-NHS was fully consumed. The reaction was monitored by TLC (EtOAc:MeOH:H2O 5:2.5:0.5). The crude was azeotropically dried with toluene under reduced pressure. The crude was redissolved in 5 mL DMF in a 50 mL round-bottom flask. The reaction was monitored by TLC (EtOAc:MeOH:H2O 10:2.5:0.5). The mixture was purified through silica column chromatography (EtOAc:MeOH 10:2.5 to EtOAc:MeOH:H2O 10:2.5:0.5) to obtain purified BB1 with a yield of 80%.

### Synthesis of Phosphonate-Branched Biotin derivatives

#### PB1: N-(Biotinyl)-L-Lysine-ε-(3-phosphonobenzamide)

BB3 (60 mg, 0.127 mmol) was dissolved in 1.6 mL H2O in a 50 mL round-bottom flask, the mixture became cloudy. TFA (400 μL, 5.23 mmol) was added. This was stirred at room temperature for 17h. The reaction was monitored by TLC (EtOAc:MeOH:H2O 5:2.5:0.5). The crude was azeotropically dried with toluene under reduced pressure to yield the Boc-removal product. The product was obtained as a slightly yellow thick gel.

The unprotected amine compound from Boc removal (42 mg, 0.086 mmol) was dissolved in 2 mL DMF. TEA (47 μL, 0.339 mmol) and the NHS ester of 3-phosphonobenzoic acid (63.1 mg, 0.237 mmol) were added. The mixture appeared cloudy and was stirred at 50 °C for 5 h. The reaction was monitored by TLC (EtOAc:MeOH:H2O 4:2:1, ran twice) and ESI-MS. The reaction had turned clear. 1 mL H2O was added to quench the reaction. The crude was azeotropically dried with toluene under reduced pressure. Analytical scale C18 RP-HPLC was used in combination with a UV-detector (254 nm), for the crude (solvent A: 0.1% TFA in water, solvent B: acetonitrile; gradient: 5-80% solvent B in 18 min). This was followed by preparative scale C18 RP-HPLC with a UV-detector (254 nm) (solvent A: 0.1% TFA in water, solvent B: acetonitrile; gradient: 5-80% solvent B in 55 min) to obtain PB1 with a yield of 62% over two steps. The product was obtained as a fluffy, white powder.

#### PB2: N-(Biotinyl)-6-aminohexanoyl-L-Lysine-ε-(3-phosphonobenzamide)

BB1 (45.6 mg, 0.0778 mmol) was dissolved in 1.6 mL H2O in a 15 mL Falcon tube, the mixture became cloudy. TFA (400 μL, 5.23 mmol) was added. This was stirred at room temperature for 22h. More TFA (200 μL, 2.62 mmol) was added. This was stirred at room temperature for 2h until the mixture became clear. The reaction was monitored by ESI-MS. The crude was azeotropically dried with toluene under reduced pressure to yield Boc-removal product. The product was obtained as a slightly yellow thick gel.

The Boc-removal product above (0.0778 mmol) was dissolved in 2.0 mL DMF in a 50 mL round-bottom glass bulb. TEA (33 μL, 0.233 mmol) and the NHS ester of 3-phosphonobenzoic acid (23.6 mg, 0.233 mmol) were added. The mixture appeared cloudy and was stirred at 50 °C for 2h. The mixture was stirred overnight at room temperature and became clear. More NHS ester (15 mg, 0.0501 mmol) was added and the reaction was stirred at 50 °C for additional 2h. The reaction was monitored by TLC (EtOAc:MeOH:H2O: 4:2:1, ran twice). 1 mL H2O was added to quench the reaction. The crude was azeotropically dried with toluene under reduced pressure. Analytical scale C18 RP-HPLC was used in combination with a UV-detector (254 nm), to analyse the crude (solvent A: 0.1% TFA in water, solvent B: acetonitrile; gradient: 5-80% solvent B in 18 min). This was followed by preparative scale C18 RP-HPLC with a UV-detector (solvent A: 0.1% TFA in water, solvent B: acetonitrile; gradient: 5-80% solvent B in 55 min) to obtain PB2 with a yield of 52% over two steps. The product was obtained as a fluffy white powder.

### *In cell* Proximity Labeling

K562 GPI-TurboID, cytosolic-TurboID, and wild-type (WT) cells were seeded and cultured in biotin-free DMEM medium supplemented, where indicated, with 50 or 100 µM biotin, DMSO, or other biotin-derivative substrates. For extracellular proximity labeling experiments, 5 mM vitamin B5 and 1.5 mM ATP were additionally included. Cells were incubated at 37 °C in a humidified atmosphere containing 5% CO₂ for the indicated time periods. Following incubation, cells were washed with PBS, pelleted by centrifugation (300 × g, 5 min), and stored at −80 °C until further processing.

### DENV2E and anti-DENV2E protein production and purification

The dengue virus serotype 2 envelope protein contained the ectodomain (amino acids 1 to 395) from virus strain KH/BID-V3803/2008 (GenBank KF955398.1), including dimer-inducing substitutions S29K, T33V, A35M, G106D, A259W, T262R, F279W and T280P [31], followed by a Twin-Strep-tag and an eight-histidine repeat. The envelope protein (DENVE2) was expressed in Expi293 cells (Thermo Fisher Scientific), purified using the Streptrap XT column (Cytiva, 29401322) using 50mM biotin, 100 mM Tris-HCl, 150 mM NaCl, 1 mM EDTA, pH 8 as elution buffer, and was subsequently buffer-exchanged to PBS. The anti-dengue virus envelope antibody C10 (anti-DENV2E) [32] was expressed in Expi293 cells (Thermo Fisher Scientific), purified with a HiTrap Protein G HP column (Cytiva, 29048581) using 0.1 M glycine-HCl pH 2.7 as elution buffer, and was subsequently buffer-exchanged to PBS.

### *In vitro* Proximity Labeling

ProteinA-TurboID was kindly donated from Vermeulen lab (Nijmegen). Ebola virus Envelop protein (Protein E) and its corresponding antibody were kindly donated by Snijder lab (Utrecht). For proximity-labeling reactions, Protein E and antibody were mixed at a 1:1 (g/g) ratio and incubated for 30 min at 37 °C with shaking at 500 rpm. Subsequently, the Protein E–antibody complex was combined with Protein A-TurboID at a 20:1 (g/g) ratio (Protein E–Ab:Protein A-TurboID) in the presence of 1 mM ATP, 5 mM MgCl₂, and 5–500 µM biotin substrate, depending on the experiment. Reactions were incubated for the indicated times at 37 °C with shaking at 500 rpm.

As a positive control for lysine accessibility, the same Protein E–Ab:Protein A-TurboID mixture was chemically biotinylated using 40 mM biotin-LC-NHS (BP-22108, BroadPharm) The reaction was incubated for 2 h at 4 °C under end-over-end rotation and subsequently quenched with 1 M Tris.

### 4-methyl-coumarin Release Assay

In vitro proximity labeling reactions were prepared as described above, except that the substrate was omitted during initial reaction setup. Reactions were prepared in duplicate and transferred to a black 96-well polystyrene assay plate with light-blocking properties. Fluorescence measurements (excitation: 380 ± 15 nm; emission: 445 ± 20 nm) were acquired using a CLARIOstar PLUS multimode plate reader. Following an initial baseline measurement at ***t*** = **0**, substrate was added to the indicated reactions, and fluorescence was subsequently measured every 5 minutes in endpoint mode for a total of 1 hour. The experiment was independently performed three times. Raw fluorescence intensities were normalized against the blank controls and log2 transformed. Statistical significance between time-course series of 4-methylcoumarin release in the presence and absence of TurboID was determined using ANOVA statistical analysis.

### Protein Extraction

Cell pellets from cultured cells were thawed on ice and resuspended in modified RIPA lysis buffer (50 mM Tris-HCl pH 7.4, 150 mM NaCl, 0.5 mM EDTA, 1 mM EGTA, 1 mM MgCl₂, 1% NP-40, 0.1% SDS, and 0.4% sodium deoxycholate (SDC)) containing fresh protease inhibitor (cOmplete mini EDTA-free, Roche), Ribonuclease A and Deoxyribonuclease I from bovine pancreas (Merck) at 50 µg/ml final concentration. After a 5-minute pre-lysis on ice, SDS was added to a final concentration of 1%. Lysates were sonicated using a UP100H ultrasonic processor (Hielscher Ultrasonics) for 1 minute (0.5 s on/off cycles, 70% amplitude) to ensure complete cell disruption and protein solubilization. Samples were then clarified by centrifugation for 30 minutes at 20817 x g at 4 °C. The resulting supernatants were transferred to LoBind microcentrifuge tubes (Eppendorf). Protein concentrations were determined using the Pierce BCA Protein Assay Kit (Thermo Fisher Scientific) according to the manufacturer’s instructions.

### SDS-PAGE and immunoblotting

Approximately 20 µg of protein lysate was loaded per lane on a Criterion XT precast 1 mm, 12% Bis-Tris Acrylamide SDS-PAGE gel (Bio-Rad). The gel was initially run at 50 V for 5 minutes to ensure even sample distribution, followed by 2 hours at 100 V for protein separation. Proteins were then transferred to 0.2 µm PVDF blotting membrane (Transfer pack, Bio-Rad) using the Trans-Blot Turbo system (Bio-Rad) for 15 minutes at 1,3M and 25V. Membranes were stained with Ponceau S (Sigma) to verify protein transfer and washed with Tris-buffered saline with 1% Tween20 (TBS-T). For detection of biotinylated proteins, membranes were blocked with 3% BSA or 5% milk powder (Nutricia Protifar) in TBST for 1–1.5 hours, followed by incubation with Streptavidin-HRP (1:2000, Cell Signaling Technologies) at 4 °C overnight with end-to-end rotation. The following day, membranes were washed three times with TBST and directly imaged using Pierce ™ ECL Plus Western Blotting Substrate (Thermo Fisher Scientific) on an Amersham Imager 600 (GE Healthcare).

### Biotin Enrichment and MS Sample preparation

Between 500 and 1000 µg of protein lysate was used for biotin enrichment. Briefly, 5–10 µL of Pierce™ NeutrAvidin Agarose beads (Thermo Fisher Scientific) were washed with modified RIPA buffer containing 0.1% SDS and then added to the protein lysate. Beads and lysate were incubated at room temperature with end-to-end rotation for 3 hours. The unbound fraction was saved for analysis. Beads were washed sequentially as follows: 2× with 2% SDS, 2× with 50 mM LiCl₂, 1% Triton X-100, and 1% SDC, 2× with 5 M NaCl, 2× with 50 mM ammonium bicarbonate (AMBIC), 2× with 30% acetonitrile (ACN), and 2× with 50 mM AMBIC. Where indicated, beads were evenly split into three aliquots for downstream analysis by on-bead digestion, biotinylated proteins elution, or biotin detection directly on beads via western blotting.

### On-bead digestion

On-bead digestion was performed using 100 ng Promega Trypsin Gold per enriched sample at 37 °C and 1000 rpm shaking overnight. Next day, additional 100 ng trypsin was added, and samples were incubated for another 3 hours with the same specified settings. Peptides were recovered from the beads by two consecutive washes with AMBIC, acidified with 2% formic acid (FA) and 0.2% trifluoroacetic acid (TFA), desalted using Oasis PRiME HLB 96-well uElution Plates (Waters), and dried in a SpeedVac.

### Biotinylated peptides elution via biotin competition

After biotin enrichment, proteins were eluted from streptavidin beads by boiling for 5 min at 95 °C in 20 µL elution buffer (200 mM NaCl, 50 mM Tris-HCl, 2% SDS, 20 mM biotin). Where indicated, additional washing steps were performed, including a final wash with 4% SDS and 50 mM DTT. The eluted biotinylated proteins were subsequently cleaned using the SP3 method.

### Whole cell lysate and in-vitro reactions SP3 clean-up

Protein cleanup was performed using the SP3 protocol adapted from Hughes et al., 2018 [33]. Hydrophobic and hydrophilic Cytiva Sera-Mag™ Carboxylate-modified magnetic beads (Fisher Scientific) were mixed in a 1:1 g/g ratio and added to the protein lysate at a 1:10 g/g protein-to-bead ratio in a final concentration of 80% ethanol. Samples were incubated for 20 minutes at room temperature with shaking at 1000 rpm. Magnetic beads were captured and washed twice with 80% ethanol, once with 100% acetonitrile (ACN), and once with 50 mM ammonium bicarbonate (AMBIC). On-bead digestion, acidification, peptide recovery, desalting, and drying were performed as described in the previous section, except trypsin or chymotrypsin ratio was adjusted to 1:50 g/g.

### Phospho-Peptides Enrichment

Phosphorylated peptides were enriched using Fe(III)-NTA cartridges (Agilent Technologies) in an automated AssayMAP BRAVO Platform (Agilent Technologies). In brief, cartridges were primed with 0.1% TFA in acetonitrile (ACN) and equilibrated with 80% ACN/0.1% TFA. Approximately 100 ug of peptides were loaded into the cartridges and washed with 80% ACN/0.1% TFA. Phosphorylated peptides were eluted with 10% ammonia in 10% Formic Acid (FA) and subsequently died in SpeedVac.

### MS Data Acquisition

Dried peptides were reconstituted in 2 % formic acid (FA) and analyzed on an Orbitrap Exploris 480 or Eclipse (Thermo Fisher Scientific). MS instruments were coupled to an UltiMate 3000 UHPLC system (Thermo Fisher Scientific). Peptides corresponding to 90% of the biotin enrichments and/or biotin elutions and 20-50% of the SP3 samples were loaded onto a C18 trap column (PepMap™ Neo, 100 Å, 5 μm, 300 μm x 5 mm; Thermo Fisher Scientific) using solvent A (0.2% FA in water) at a flow rate of 30 μL/min. Peptide separation was performed on a ReproSil-Pur (120 Å C18-AQ, 1.9 µm, 75 µm x 50 cm) in-house-packed (bulk media from Dr. Maisch) analytical column with integrated emitter at a flow rate of 300 nL/ min using a 90 min or 60 minutes gradient depending on the experiment. Solvent B consisted of 0.1% FA in 80% acetonitrile. After peptide elution, the analytical column was washed at 99% solvent B and subsequently re-equilibrated at 4% solvent B.

For both Exploris 480 and Eclipse, peptides were ionized by nano-electrospray (nNSI) using a static spray voltage of 2 kV, and the capillary temperature was set to 275 °C. Mass spectrometry data were acquired in data-dependent (DDA). MS1 full scan spectra were acquired in the Orbitrap at a resolution of 60,000 between a range of 375 and 1600 m/z. Automatic gain control (AGC) target was set to standard and an RF lens setting of 40% was used. The most intense precursor ions were selected for further fragmentation with an intensity threshold of 50,000, an included charge state of 2-6 and a dynamic exclusion mode set to ‘Custom” with a duration of 14 s and mass tolerance set to ± 10 ppm. DDA cycle time was 1 second. MS2 scans were acquired at a resolution of 15,000 with first mass set to 120 m/z, with a ‘standard’ AGC target and normalized collision energies of 28% and a RF Lens of 50%. For both MS1 and MS2 scans, the maximum injection time was set to ‘auto’, data were acquired in profile mode with positive polarity, and in-source fragmentation was disabled.

### DDA Data processing

Raw DDA-MS files were searched against FASTA databases using FragPipe v23.1 [34]. For cell culture samples, the human UniProt FASTA database (downloaded October 2024; 20,441 entries) was used, with the TurboID sequence manually added. Contaminant and decoy sequences were generated using the built-in FragPipe functions. Peptide identification and quantification were performed using MSFragger v4.4.1, IonQuant v1.11.20, and PTM-Shepherd v3.0.2 with default settings unless otherwise stated. The maximum number of missed cleavages was set to two and precursor and fragment mass tolerances were set to 20 ppm. Methionine oxidation and protein N-terminal acetylation were included as variable modifications. Additional lysine modifications were included where indicated, as described in Table 1. Peptide-spectrum match (PSM) validation was performed using Percolator with a false discovery rate (FDR) threshold of 1%. Match-between-runs (MBR) was enabled.

For in vitro biotinylation reactions with Protein A-TurboID, raw DDA-MS data were initially analyzed using the default PTM open-search workflow and subsequently reanalyzed using the LFQ workflow in FragPipe with standard settings unless otherwise stated. For both analyses, all raw DDA-MS files from in vitro biotinylation replicates were searched against either (i) a custom small database containing the sequences of Ebola envelope protein, human IgG heavy and light chains, and Protein A-TurboID provided by collaborators (Supplementary Data), or (ii) a larger database consisting of the previously described human UniProt FASTA database with the provided sequences manually appended. Contaminant and decoy sequences were added using the built-in FragPipe functions. For tryptic digests, cleavage specificity was set to “stricttrypsin”, whereas for chymotryptic digests, specificity was set to “chymotrypsin”. In both cases, the maximum number of missed cleavages was set to two. Precursor and fragment mass tolerances were set to either 20 ppm or 5 ppm, as indicated.

For PTM open searches, the precursor mass search range was set from −150 to +1000 Da and variable modification searches were restricted to lysine residues (K). Peptide lengths were constrained between 7 and 50 amino acids. Multiple variable modifications on a single residue were not permitted, with a maximum of three variable modifications per peptide and a maximum of 5000 modification combinations. Methionine oxidation and protein N-terminal acetylation were included as variable modifications. PTM validation was performed using PTM-Shepherd, and match-between-runs (MBR) was enabled for open-search analyses. For targeted searches, the same settings were applied except that specific lysine modifications were included as defined in Table 1. Precursor and fragment mass tolerances were set to either 20 ppm (standard) or 5 ppm (restricted), as indicated. LFQ quantification was enabled, and MBR was disabled for targeted searches.

### DDA Data Analysis

Open-search results were analyzed using the PTM-Shepherd global modification summary output file (global.modsummary.tsv). Briefly, modifications identified in fewer than 0.5% of peptide-spectrum matches (PSMs) within a given sample were excluded from further analysis. The total number of PSMs assigned to each modification was subsequently compared across samples to assess whether the observed mass shifts could be attributed to the respective biotin derivatives used in the experiments. Targeted-search results were analyzed using the psm.tsv output files generated for all experiments. For each peptide, the percentage of modified peptide intensity was calculated by dividing the intensity of a given modified peptide species by the summed intensity of all modified and unmodified forms of the corresponding peptide.

### Molecular structure analysis

AlphaFold [35] was used to predict the structure of the Protein A–TurboID fusion protein using the FASTA sequence provided in the Supplementary Information. The prediction was performed using the AlphaFold Server on 2026-01-29.

To model the proximity distances between TurboID and its target (Dengue 2 envelope glycoprotein) a stepwise structural alignment strategy was applied. First, the ScFv (EDE1C10)-Dengue 2 envelope protein complex (PDB: 4UT9; [36]) was aligned with the Dengue 2 envelope glycoprotein dimer structure (PDB: 6WY1; [31]) to place the antigen in the context of the full envelope dimer configuration. Next, the variable region of the antibody in this complex was aligned to a full-length IgG antibody structure (PDB: 1HZH; [37]) to reconstruct the complete antibody architecture. Subsequently, the Fc region of the aligned IgG model was superimposed onto the Fc-bound Protein A structure (PDB: 1L6X; [38]) to define the Protein A–IgG interaction interface. Finally, the AlphaFold-predicted Protein A–TurboID fusion structure was aligned to Protein A in the Fc-bound complex, enabling positioning of the TurboID domain relative to the antibody-protein complex configuration.

## Acknowledgments

We thank Zowi Huinen, Jelle van Schooten, and Jinne Pruis for optimizing and providing the plasmid constructs used to evaluate biotin derivatives in tumor cell lines expressing GPI-TurboID or cytosolic TurboID. We are grateful to Pablo Henneman for initiating and conducting the first experiments exploring the use of SS-biotin in our extracellular proximity-labeling workflow. We further thank Adinda Kok for providing purified DENV2 envelope protein and its corresponding antibody (anti-DENV2-E; C10), and Michiel Vermeulen for providing purified Protein A–TurboID. These reagents were essential for the completion of the *in vitro* biotinylation studies. Finally, we thank Marg Baggelaar for insightful scientific discussions and valuable conceptual contributions, including the suggestion to validate the transamidation reaction through fluorescence release from biotin-4-aminomethylcoumarin (biotin-AMC).

## Supplementary Data

**Figure S1.**
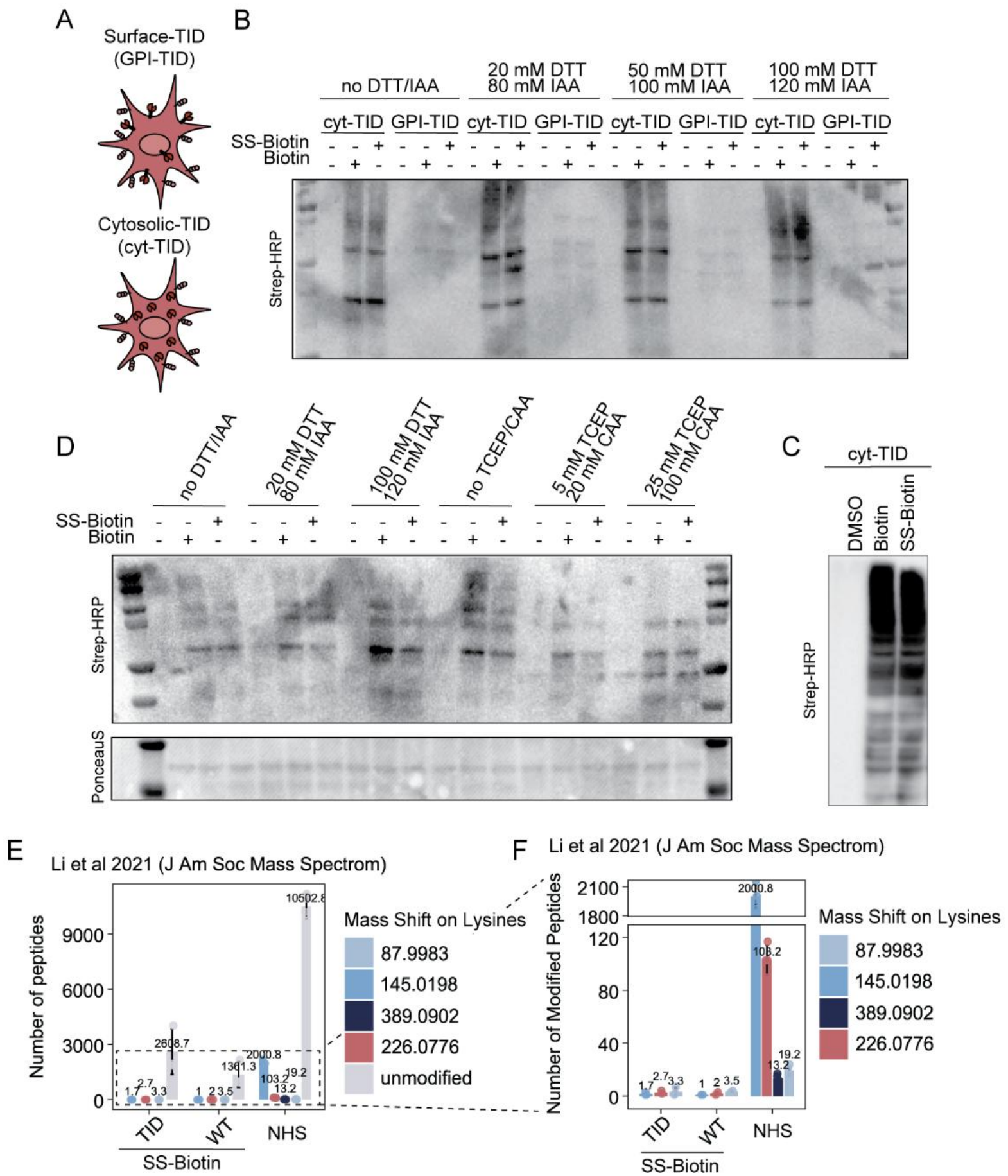
TurboID-mediated SS-biotin labeling is not reversed by reduction (Extended data). **A)** Schematic representation of K562 cells expressing extracellular TurboID (GPI-TID) or cytosolic TurboID (cyt-TID). **B)** Streptavidin-HRP detection of biotinylated proteins in whole-cell lysates treated under reducing and alkylating conditions from cells expressing cytosolic or extracellular TurboID, incubated with 100 µM biotin or SS-biotin for 3h at 37°C. **C)** Streptavidin-HRP detection of biotinylated proteins in lysates from cytosolic TurboID-expressing cells treated with DMSO or 100 µM biotin or SS-biotin. Biotin labeling was performed overnight to ensure sufficient biotinylation signal for MS-detection. **D)** Streptavidin-HRP detection of biotinylated proteins in whole-cell lysates treated under reducing and alkylating conditions from extracellular TurboID-expressing cells incubated with 100 µM biotin or SS-biotin for 3h at 37°C. **E)** Reanalysis of raw data from Li et al. (2021; MASSIVE dataset MSV000087256), showing the number of identified peptides and their corresponding modifications. **F)** Zoom-in of the previously presented reanalysis of raw data from Li et al. (2021; MASSIVE dataset MSV000087256), showing the number of identified modified peptides detected for each modification type.

**Figure S2.**
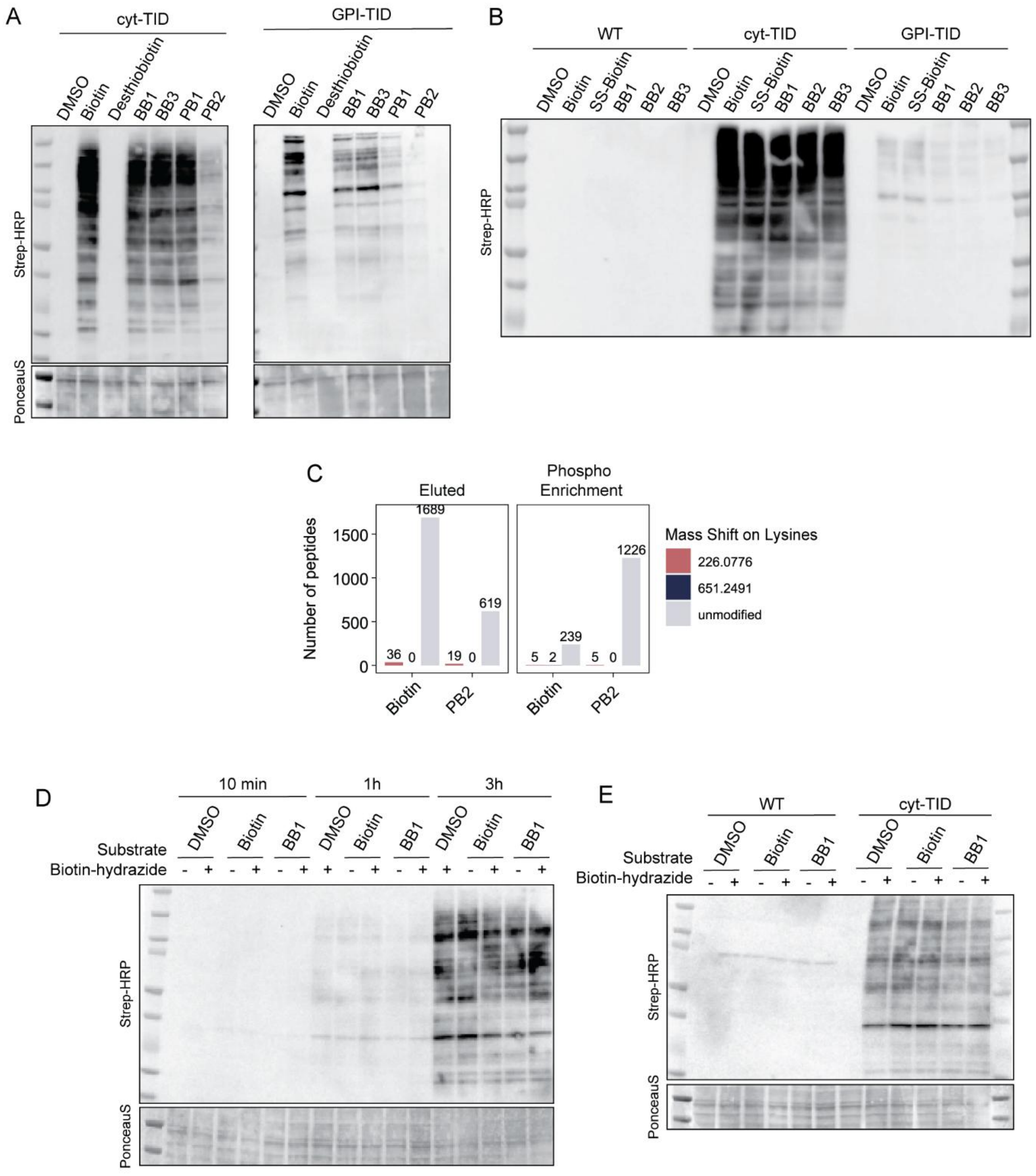
TurboID utilizes distinct biotin derivatives for proximity labeling (Extended data). **A)** Streptavidin-HRP detection of biotinylated proteins in cytosolic TurboID (cyt-TID) or extracellular-TurboID (GPI-TID-expressing cells after incubation with different biotin derivatives. Ponceau staining indicates equal protein loading (bottom). **B)** Streptavidin-HRP detection of biotinylated proteins in WT, cytosolic TurboID- or extracellular TurboID-expressing cells after incubation with different biotin derivatives (top). Ponceau staining indicates equal protein loading (bottom). **C)** Number of peptides identified with the expected modifications. Peptides were either eluted from streptavidin beads (left) or enriched from whole-cell lysates using phospho-enrichment (right). **D)** Streptavidin-HRP detection of biotinylated proteins in whole-cell lysates from cytosolic TurboID-expressing cells after 10 min, 1h or 3h incubation at 37°C with or without 100 µM Biotin in the presence or absence of 50 µM Biotin hydrazine (BH). Ponceau staining indicates equal protein loading (bottom). **E)** Streptavidin-HRP detection of biotinylated proteins in whole-cell lysates from WT or cytosolic TurboID-expressing cells after 1h incubation at 37°C with or without 100 µM Biotin or Biotin-BB1 in the presence or absence of 50 µM Biotin hydrazine (BH). Ponceau staining indicates equal protein loading (bottom).

**Figure S3.**
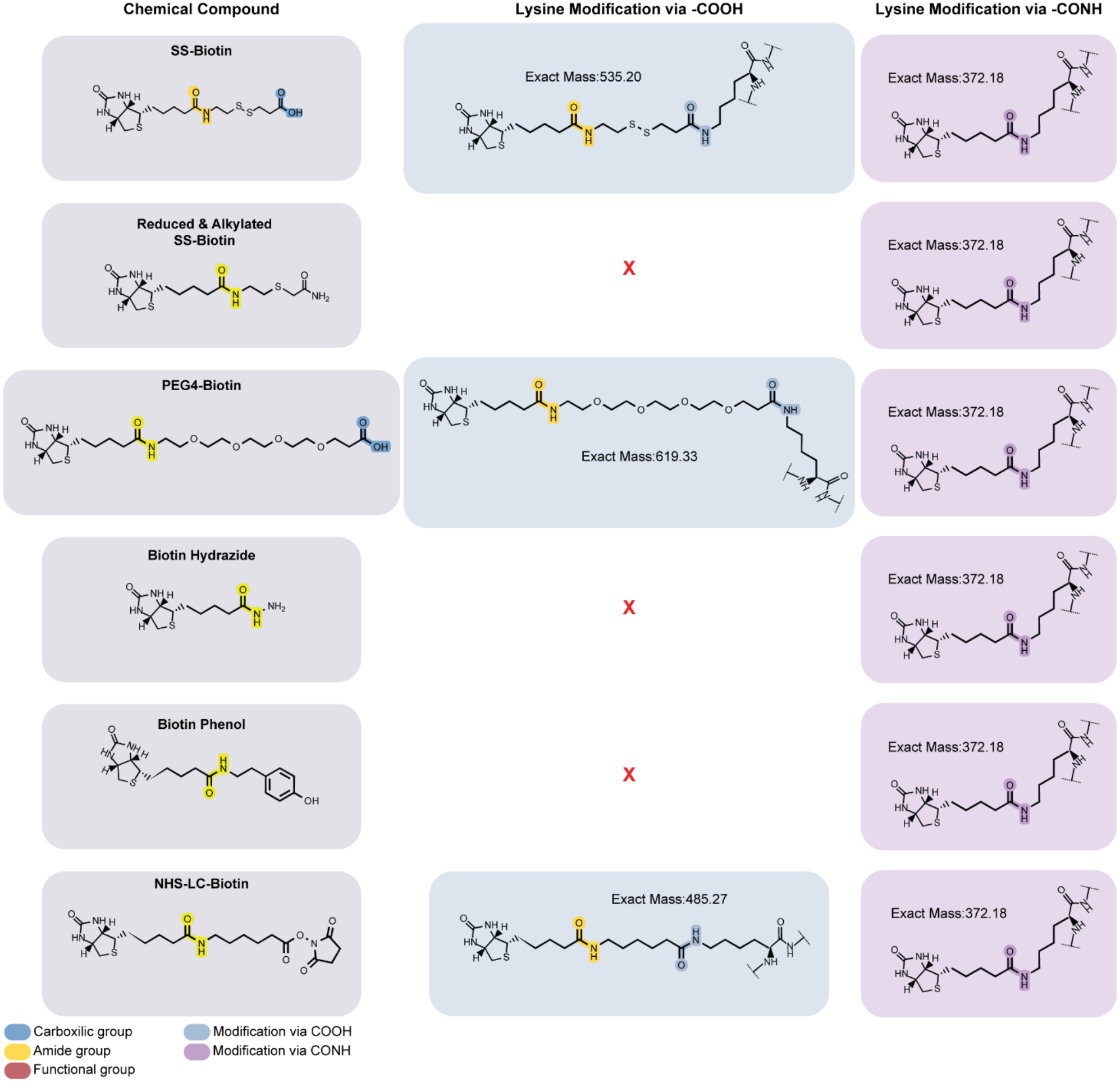
Possible chemical reactions of biotin derivatives with TurboID - part **I.** The unmodified chemical structures are shown in grey (left). Theoretical reactions assuming TurboID utilizes carboxylic acid groups for lysine modification are shown in blue (middle). For compounds lacking a carboxyl (COOH) group, no reaction is theoretically possible, and this is indicated by a red cross. Theoretical reactions assuming utilization of the amide bond instead are shown in purple (right). Functional groups are color-coded as follows: carboxylic acid (blue), amide bond (yellow), and functionalized moieties (red).

**Figure S4.**
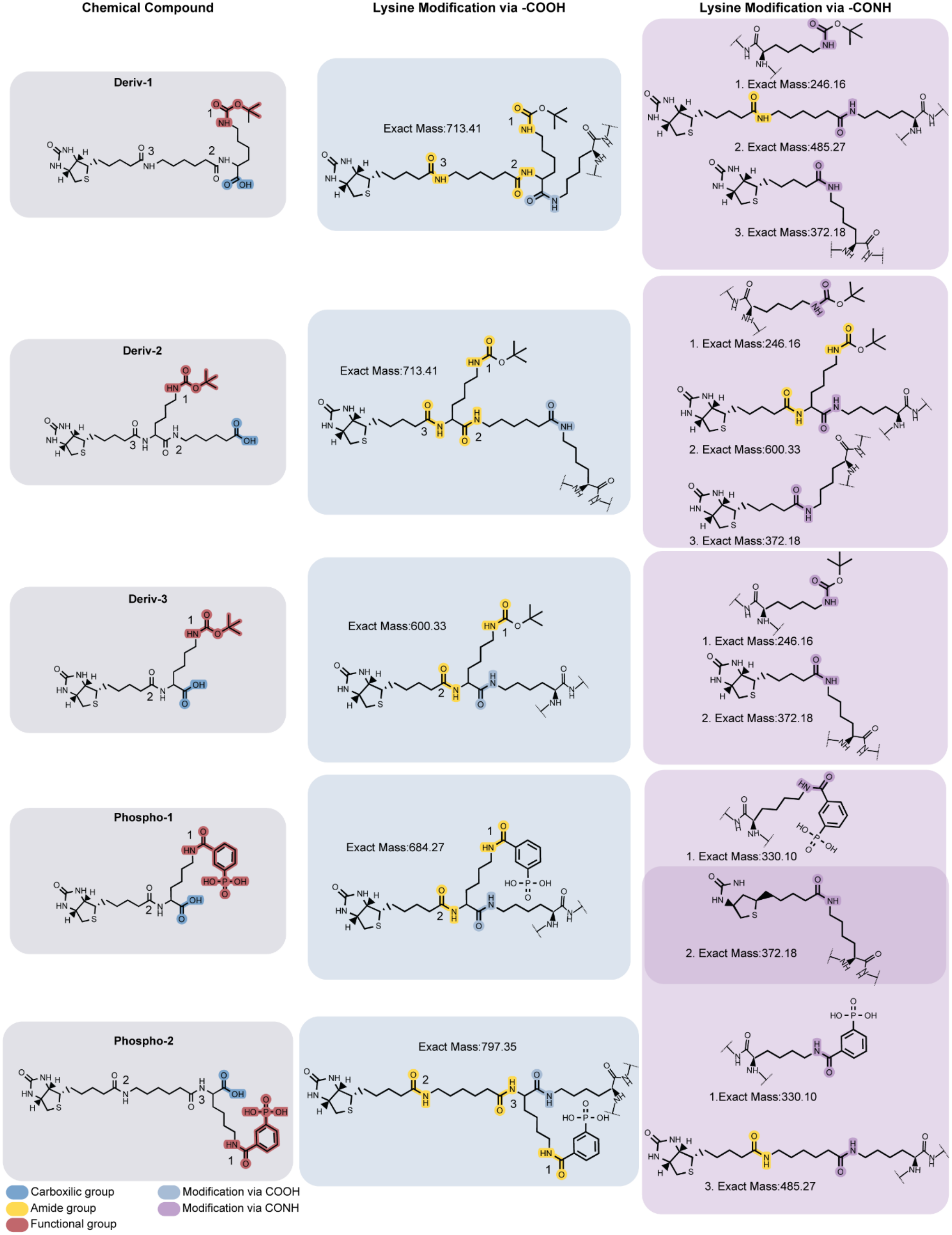
Possible chemical reactions of biotin derivatives with TurboID-part II. The unmodified chemical structures are shown in grey (left). Theoretical reactions assuming TurboID utilizes carboxylic acid groups for lysine modification are shown in blue (middle). For compounds lacking a carboxyl (COOH) group, no reaction is theoretically possible, and this is indicated by a red cross. Theoretical reactions assuming utilization of the amide bond instead are shown in purple (right). Functional groups are color-coded as follows: carboxylic acid (blue), amide bond (yellow), and functionalized moieties (red).

**Figure S5.**
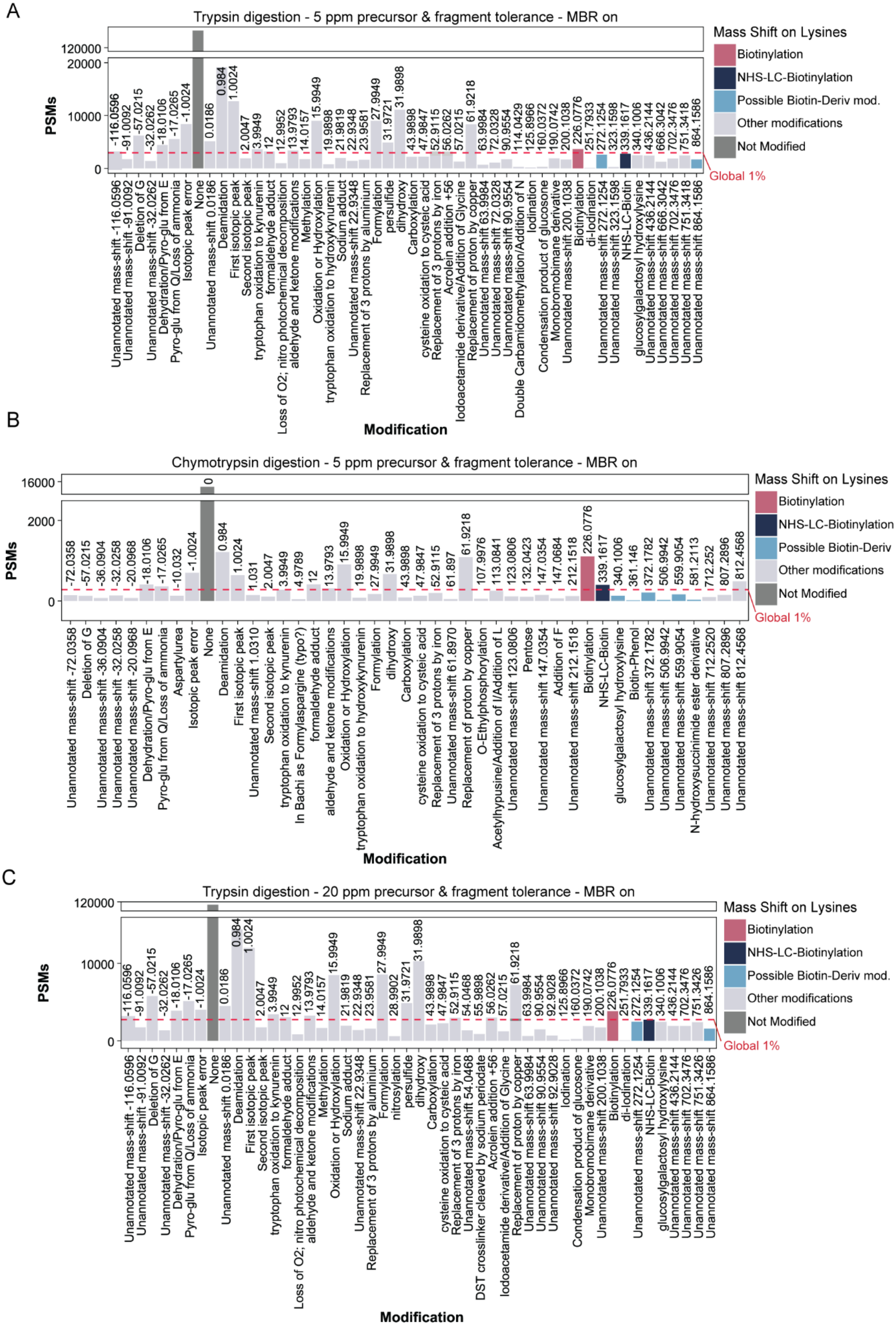
Open search results did not reveal additional significant lysine modifications. A-C) Open search results for post-translational modifications (PTMs) on lysine residues in the in vitro DENV2-E/anti-DENV2-E + proteinA-TurboID system showing observed mass shifts, their typical assigned modifications, and the number of peptide-spectrum matches (PSMs) containing each mass shift across all samples. Only PTMs present in at least 1% of each sample total PSMs were included. The red dotted line indicates the global 1% threshold (1% of total PSMs identified across all samples in the open search). **A)** Open search after trypsin digestion using 5 ppm precursor and fragment tolerance **B)** open search after chymotrypsin digestion using 5 ppm precursor and fragment tolerance and **C)** Open search after trypsin digestion using 20 ppm precursor and fragment.

**Figure S6.**
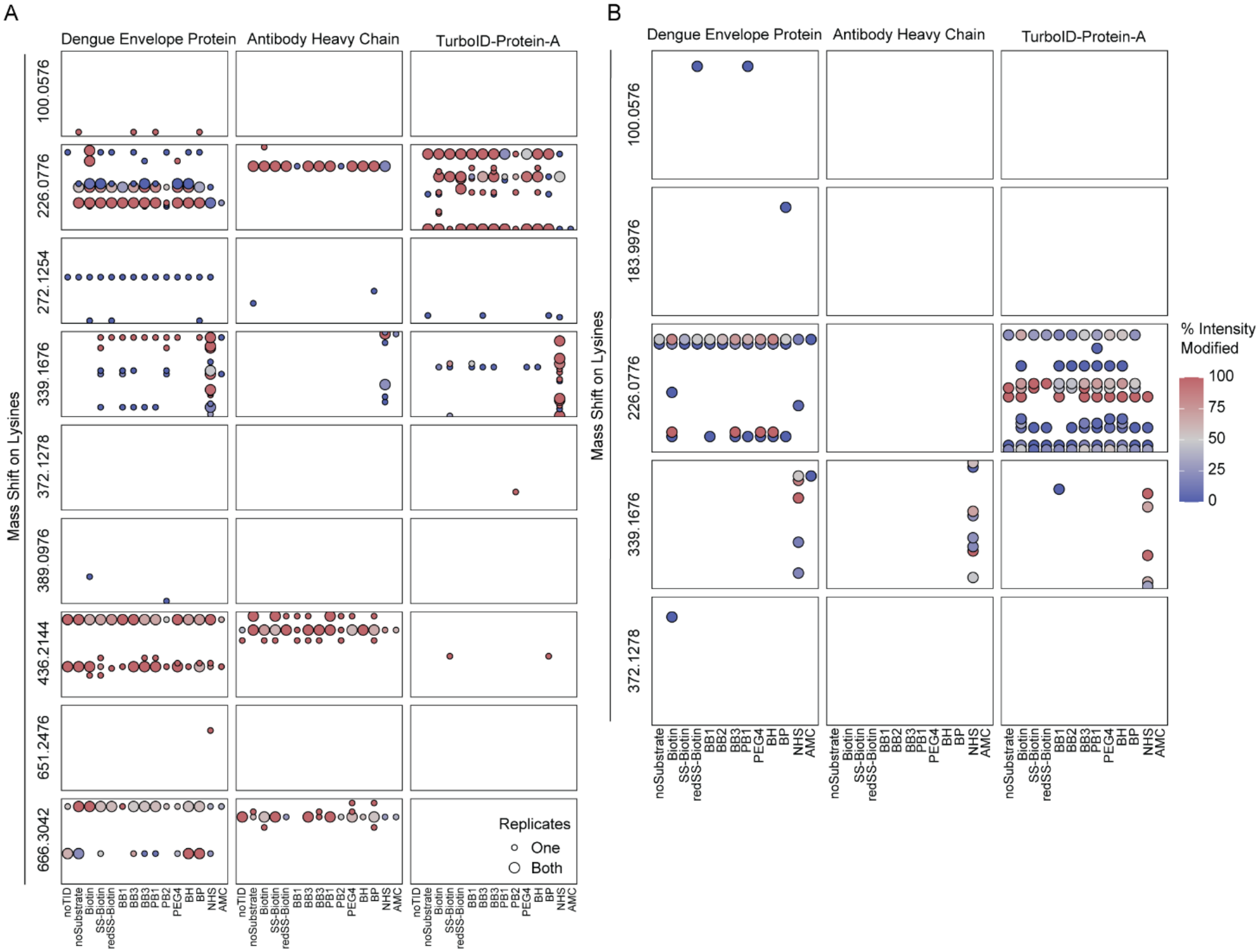
Complete overview of identified modified peptides of in vitro biotinylation reactions with different biotin derivatives after trypsin (A) or chymotrypsin (B) digestion. Each row panel represents a distinct mass shift, and each column panel represents the protein to which the identified peptide belongs. Bubble size indicates the number of reaction replicates in which the peptide was identified. Color represents the percentage of peptide intensity assigned to the modified form.

**Figure S7.**
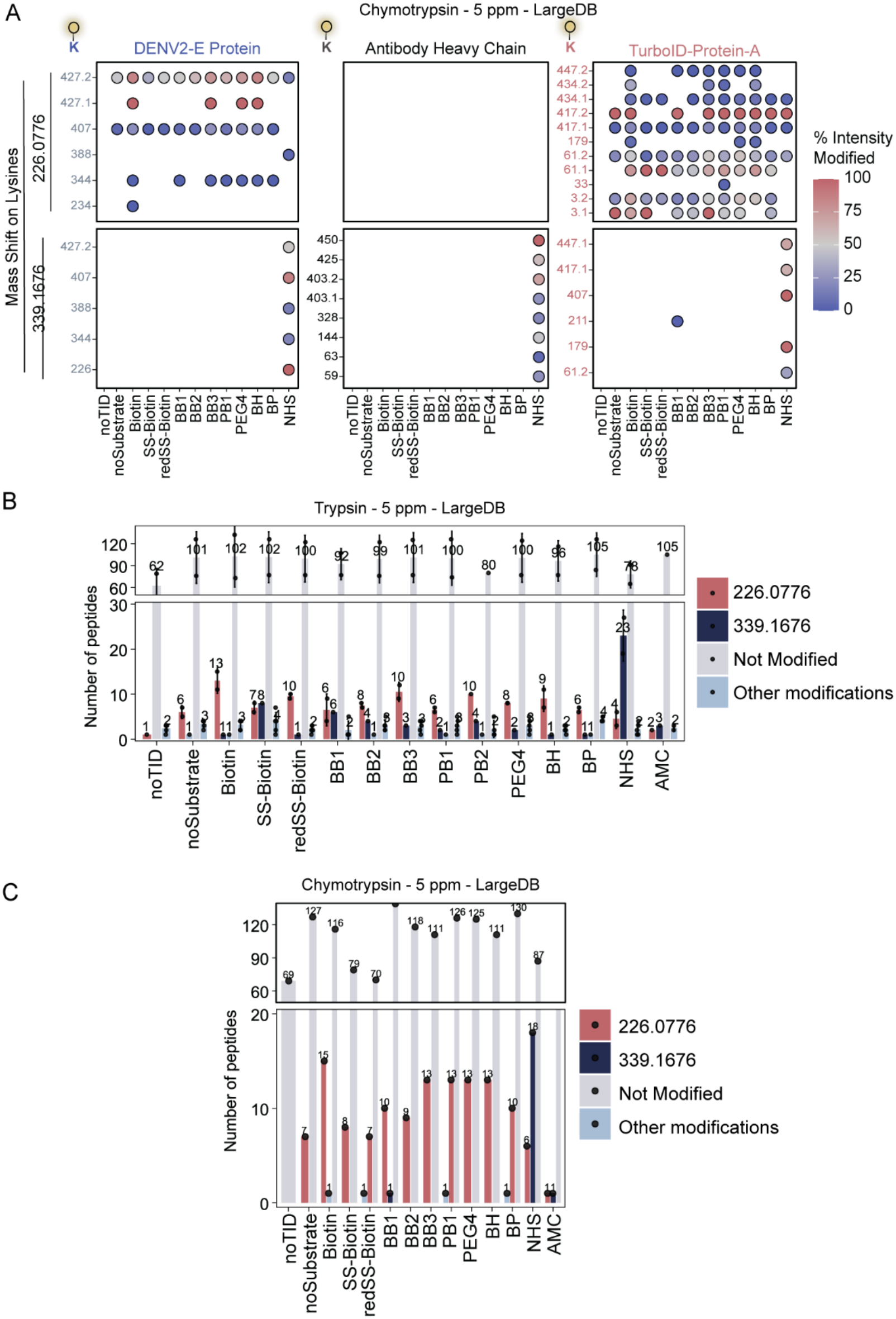
TurboID biotinylates proteins via an alternative chemical reaction involving transamidation (Extended data) **A)** Global mass spectrometry analysis of in vitro biotinylation reactions after chymotrypsin digestion. Each bubble represents a detected modified peptide sequence, and the number represents the lysine position in the 3D model; bubble size reflects the number of replicates in which the peptide was identified as modified (either with 226.0776 or 339.1617 Da). Colors indicate the percentage of total peptide intensity assigned to each lysine modification state. The same sample was chemically biotinylated with NHS-LC-Biotin for positive control of accessible lysines. **B)** Number of peptides and the modifications identified after trypsin digestion of DENV2-E + anti-DENV2-E + ProtA-TID **C)** Number of peptides and the modifications identified after chymotrypsin digestion of DENV2-E + anti-DENV2-E + ProtA-TID.

**Figure S8.**
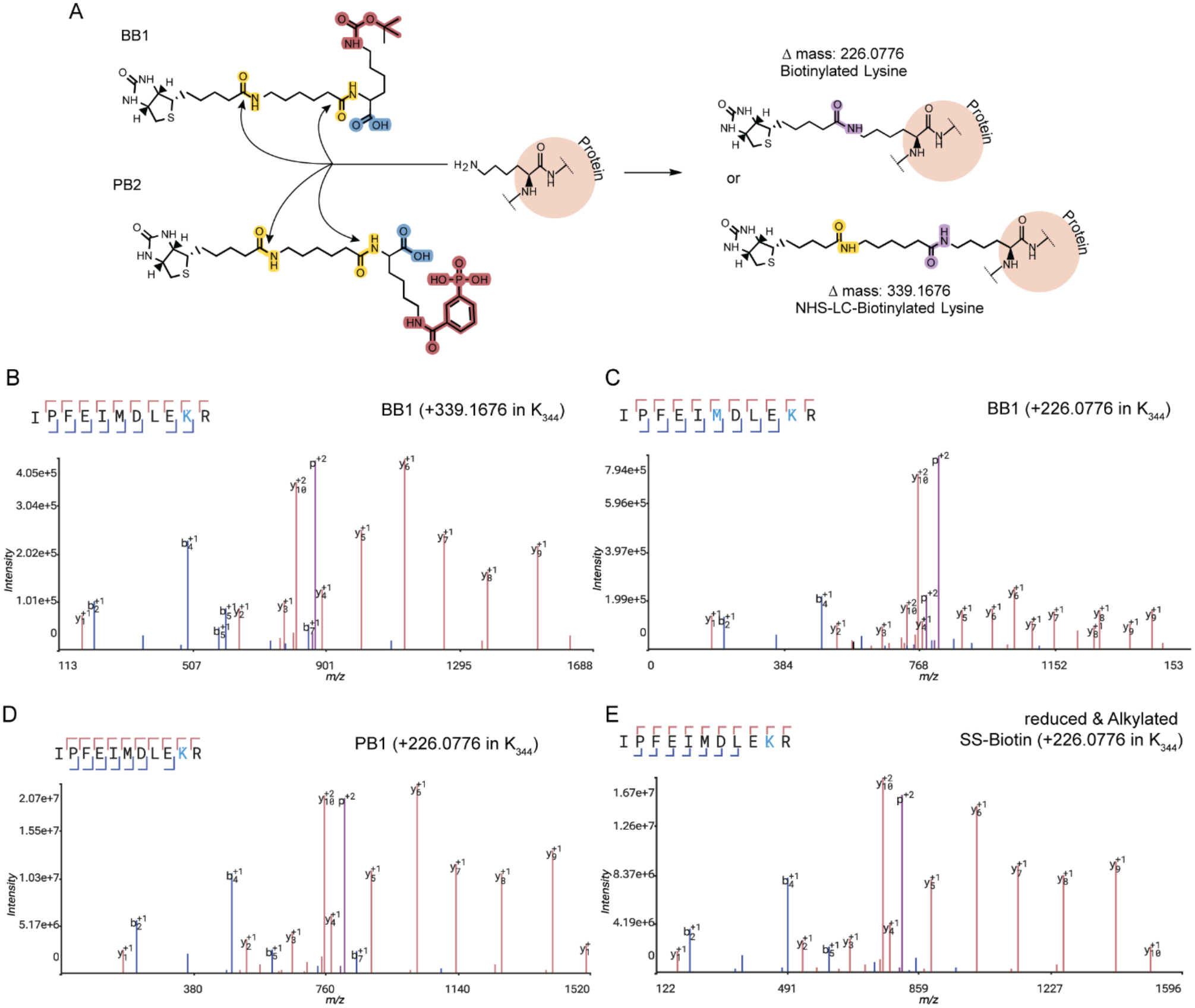
TurboID biotinylates proteins via an alternative chemical reaction involving transamidation (Extended data). **A)** Schematic of possible chemical reactions in TurboID-mediated transamidation. Due to the presence of two amide bonds in certain biotin derivatives, TurboID could potentially utilize either bond for proximal protein biotinylation, resulting in two distinct mass shifts on lysine residues (226.0776 Da and 339.1617 Da). **B–C)** MS spectra of the IPFEIMDLEKR peptide showing both 226.0776 Da and 339.1617 Da mass shifts on the lysine residue following addition of biotin-BB1. **D)** MS spectrum of the IPFEIMDLEKR peptide showing a 226.0776 Da mass shift on lysine after addition of biotin-PB1. **E)** MS spectrum of the IPFEIMDLEKR peptide showing a 226.0776 Da mass shift on lysine after addition of reduced and alkylated SS-biotin.

**Figure S9.**
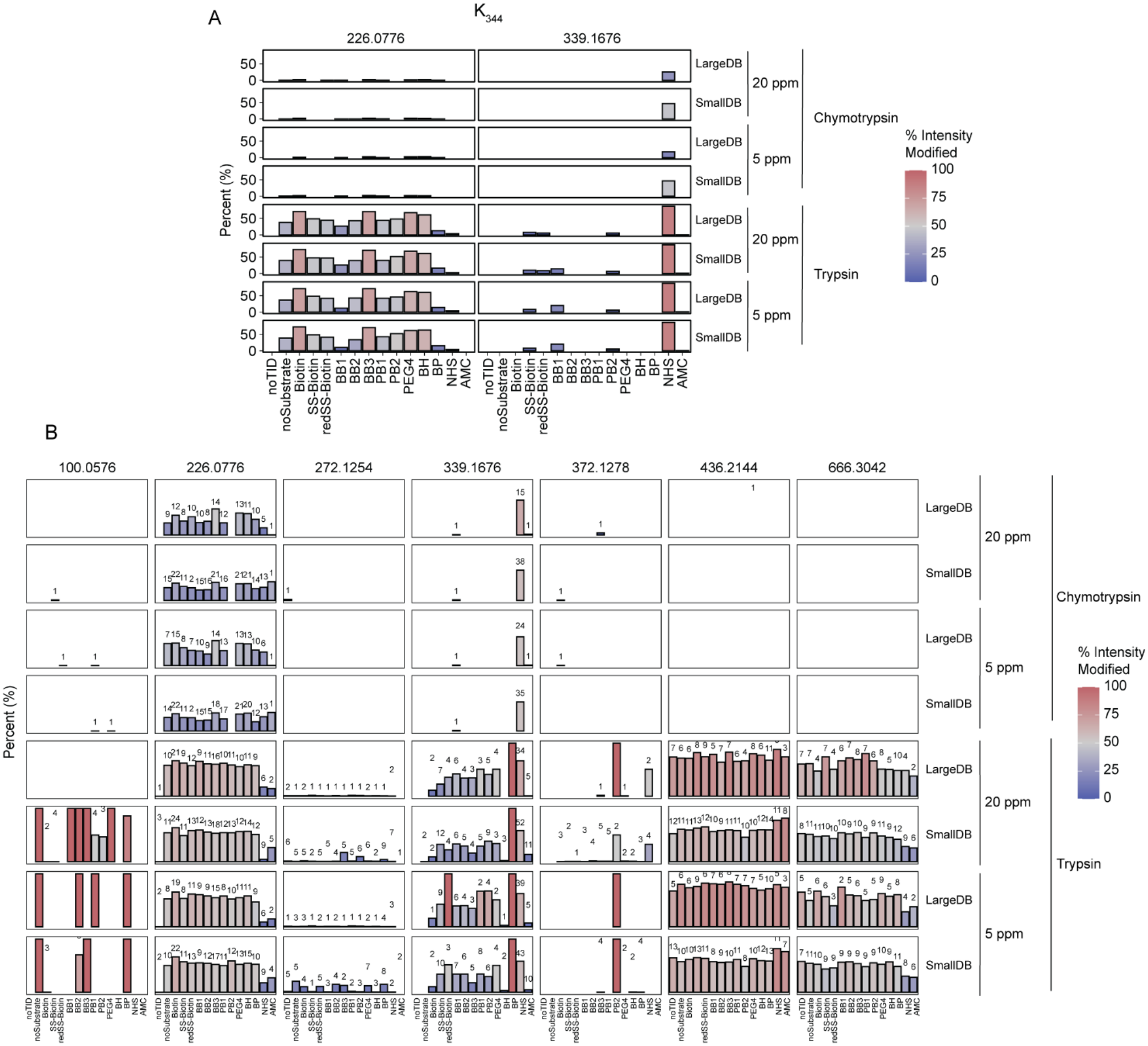
TurboID biotinylates proteins via an alternative chemical reaction involving transamidation (Extended Data II). **A)** Percentage of modification of the DENV2-E lysine-344-containing peptide with biotin (226.0776 Da) or LC-biotin (339.1617 Da) across all samples, analyzed using four different PTM search settings (large or small database; 5 or 20 ppm precursor and fragment mass tolerance) and two enzymatic digestion strategies. **B)** Average percentage of peptide modification observed in different in vitro labeling reactions using distinct biotin derivatives (all detected modifications shown). Numbers represent the number of peptides detected with that mass shift.

**Figure S10.**
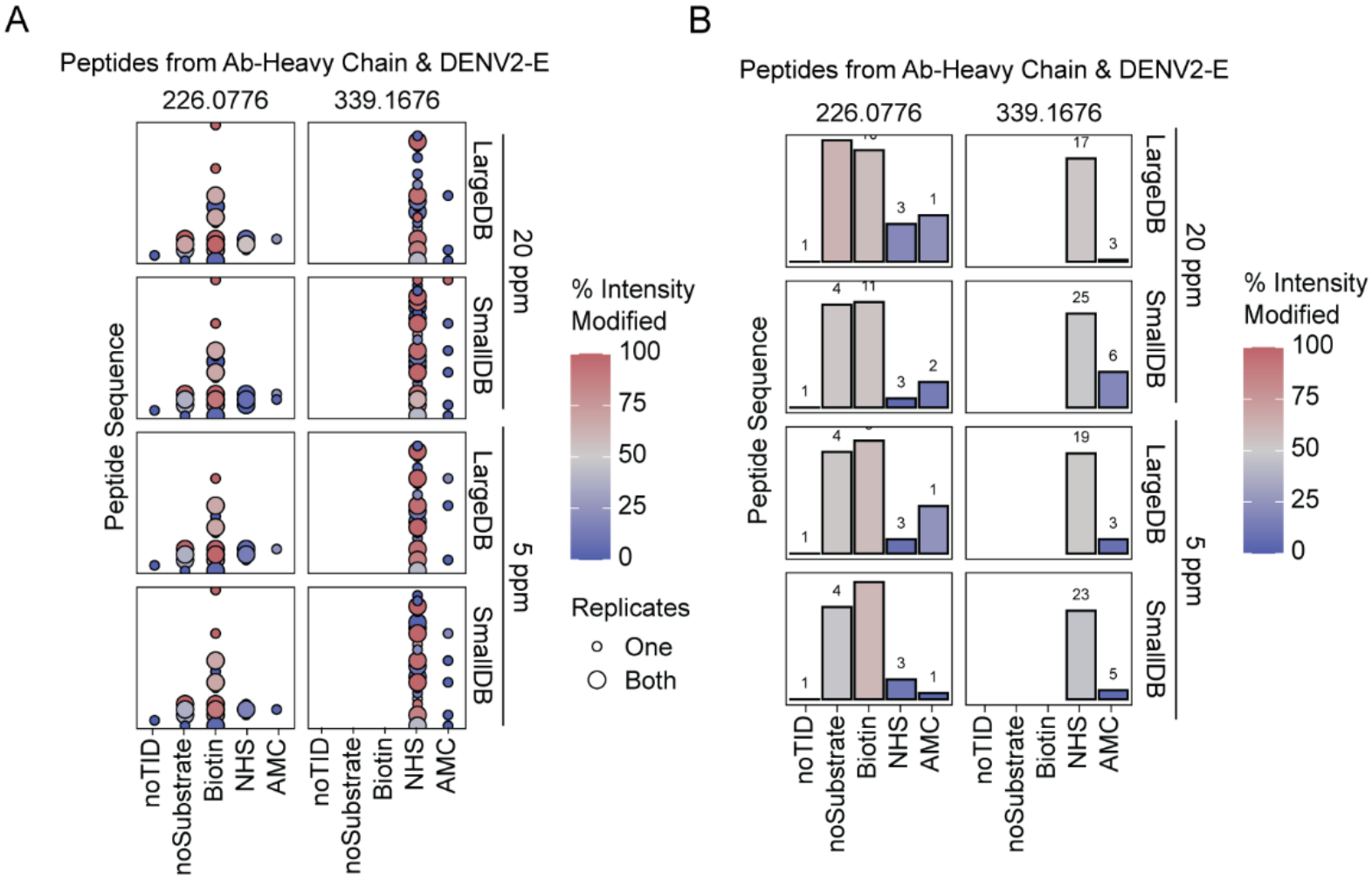
TurboID transamidation activity releases the functional group from biotin derivatives via amide bond modification (Extended data). A) Global mass spectrometry analysis of in vitro biotinylation reactions excluding TurboID peptides. Each bubble represents a detected modified peptide sequence; bubble size reflects the number of replicates in which the peptide was identified as modified (226.0776 Da or 339.1617 Da). Colors indicate the proportion of total peptide intensity assigned to each lysine modification state. PTM analysis was performed using different search parameters as previously described. B) Percentage of modified DENV2-E and anti-DENV2 peptides with biotin (226.0776 Da) or LC-biotin (339.1617 Da) across all samples using four PTM search settings (large or small database; 5 or 20 ppm precursor and fragment mass tolerance).

**Figure S11.**
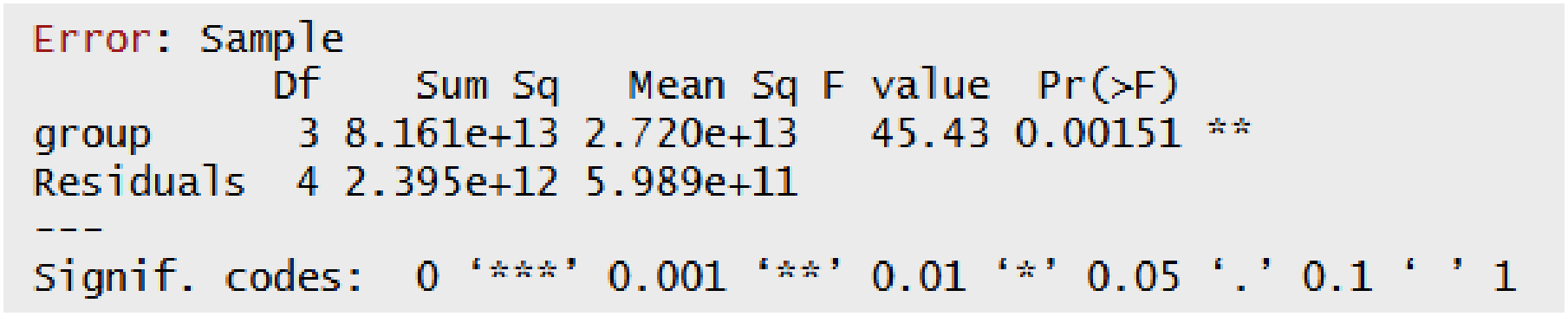
ANOVA test for AMC test release corresponding to Fig.4B.

**Figure S12.**
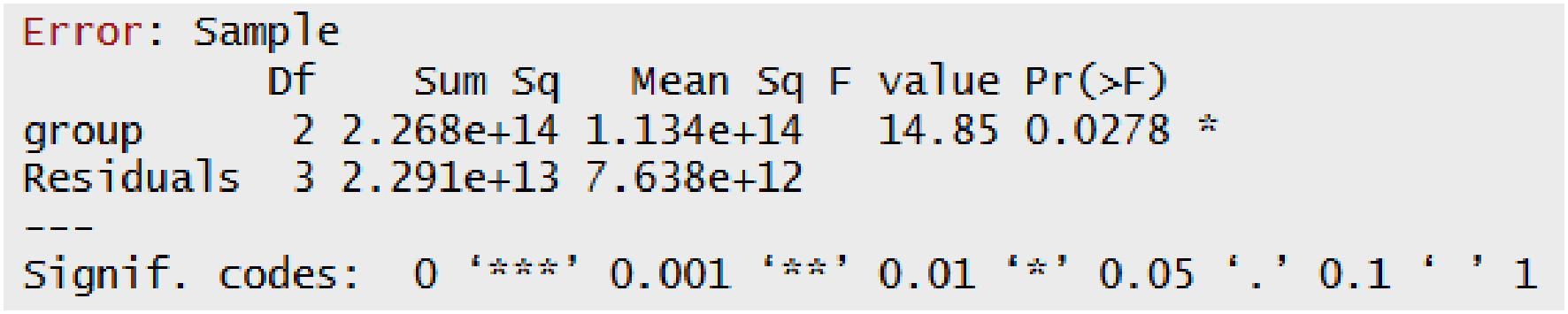
ANOVA test for AMC test release (Exp5) corresponding to Fig.4C.

## Protein sequences for in-vitro biotinylation studies

>sp|ProtATID|ProtATID_ECOLI ProteinA-TurboID OS=E Coli OX=TID GN=TID PE=TID SV=TID

SLKDDPSQSANLLSEAKKLNESQAPKADNKFNKEQQNAFYEILHLPNLNEEQRNGFIQSLKDDPSQSANLLAEAKKLNDAQAPKADNKFNKEQQNAFYEILHLPNLTEEQRNGFIQSLKDDPSVSKEILAEAKKLNDAQAPKKDNTVPLKLIALLANGEFHSGEQLGETLGMSRAAINKHIQTLRDWGVDVFTVPGKGYSLPEPIPLLNAKQILGQLDGGSVAVLPVVDSTNQYLLDRIGELKSGDACIAEYQQAGRGSRGRKWFSPFGANLYLSMFWRLKRGPAAIGLGPVIGIVMAEALRKLGADKVRVKWPNDLYLQDRKLAGILVELAGITGDAAQIVIGAGINVAMRRVEESVVNQGWITLQEAGINLDRNTLAATLIRELRAALELFEQEGLAPYLPRWEKLDNFINRPVKLIIGDKEIFGISRGIDKQGALLLEQDGVIKPWMGGEISLRSAEK

>sp|C10_IgG_HC|C10_IgG_HC C10 Antibody Heavy Chain OS=Homo Sapiens OX=HC GN=HC PE=HC SV=HC

EVQLVESGAEVKKPGASVKVSCKASGYTFTSYAMHWVRQAPGQRLEWMGWINAGNGNTKYSQKFQDRVTITRDTSASTAYMELSSLRSEDTAIYYCARDKVDDYGDYWFPTLWYFDYWGQGTLVTVSSASTKGPSVFPLAPSSKSTSGGTAALGCLVKDYFPEPVTVSWNSGALTSGVHTFPAVLQSSGLYSLSSVVTVPSSSLGTQTYICNVNHKPSNTKVDKKVEPKSCDKTHTCPPCPAPELLGGPSVFLFPPKPKDTLMISRTPEVTCVVVDVSHEDPEVKFNWYVDGVEVHNAKTKPREEQYNSTYRVVSVLTVLHQDWLNGKEYKCKVSNKALPAPIEKTISKAKGQPREPQVYTLPPSRDELTKNQVSLTCLVKGFYPSDIAVEWESNGQPENNYKTTPPVLDSDGSFFLYSKLTVDKSRWQQGNVFSCSVMHEALHNHYTQKSLSLSPGK

>sp|C10_IgG_LC|C10_IgG_LC C10 Antibody Light Chain OS=Homo Sapiens OX=LC GN=LC PE=LC SV=LC

QSALTQPASVSGSPGQSITISCTGTSSDVGGFNYVSWFQQHPGKAPKLMLYDVTSRPSGVSSRFSGSKSGNTASLTISGLQAEDEADYYCSSHTSRGTWVFGGGTKLTVLGQPKAAPSVTLFPPSSEELQANKATLVCLISDFYPGAVTVAWKADSSPVKAGVETTTPSKQSNNKYAASSYLSLTPEQWKSHRSYSCQVTHEGSTVEKTVAPTECS

>sp|E_protein|E_protein E Protein OS=Dengue OX=EP GN=EP PE=EP SV=EP

MRCIGISNRDFVEGVSGGSWVDIVLEHGKCVTVMMKNKPTLDFELIKTEAKQPATLRKYCIEAKLTNTTTESRCPTQGEPSLKEEQDKRFVCKHSMVDRGWGNGCDLFGKGGIVTCAMFTCKKNMEGKIVQPENLEYTIVVTPHSGEEHAVGNDTGKHGMEIKVTPQSSITEAELTGYGTVTMECSPRTGLDFNEMVLLQMENKAWLVHRQWFLDLPLPWLPGADKQESNWIQKETLVTFKNPHAKKQDVVVLGSQEGWMHRALTGATEIQMSSGNLLWPGHLKCRLRMDKLQLKGMSYSMCTGKFKVVKEIAETQHGTIVIRVQYEGDGSPCKIPFEIMDLEKRYVLGRLITVNPIVTEKDSPVNIEAEPPFGDSYIIIGVEPGQLKLNWFKKGGGSAWSHPQFEKGGGSGGGSGGSAWSHPQFEKHHHHHHHH

## Notes

### Competing Interest Statement

The authors have declared no competing interest.

### Funding

- Dutch Research Council: Project 184.034.019, OCENW.XL21.XL21.027

